# Borrowing strength from relatives improves niche and distribution estimates for data-poor species

**DOI:** 10.64898/2026.12.11.773376

**Authors:** Shubhi Sharma, Jeremy Cohen, Walter Jetz

## Abstract

Knowing where species occur underpins biogeography, tracking biodiversity change, and conservation planning. Yet many species have too few occurrence records for standard species distribution models (SDMs) to estimate their distributions reliably. These data-deficient species are routinely excluded, biasing macroecological inference and conservation priorities towards well-sampled taxa and regions. Here, we introduce a framework that extends SDMs to data-deficient species by borrowing strength from related taxa, linking species through shared evolutionary history and environmental responses while integrating occurrence data, expert ranges, and environmental variables. Applied to hummingbirds across the Americas, a comparatively well-sampled radiation spanning a gradient of data availability, incorporating phylogenetic information improved niche and distribution estimates significantly for data-deficient species and improved estimates for data-rich species. The framework also accurately predicted distributions for species withheld entirely from training, demonstrating its applicability to species lacking occurrence records. These gains carry conservation consequences: incorporating phylogeny shifted protection scores for over half of species, more often toward greater protected-area coverage. Our framework offers a principled way to bring data-deficient species into distribution modeling and conservation assessment, extending both to the taxa and regions where data collection remains hardest.

## Introduction

Species distributions underpin biogeographic inference, macroecological synthesis, and conservation decision-making, and have a foundational role in biodiversity monitoring, assessment, and forecasting^1,2^. Yet for most of Earth’s biodiversity, species distributions remain poorly characterized: species occurrence data are heavily biased toward a small subset of taxa and regions, leaving large portions of the tree of life sparsely documented^3–7^. Across animals, plants, and insects, most described species have fewer than 30 vetted occurrence records available globally, and substantially fewer after standard data-cleaning procedures, creating persistent taxonomic and geographic blind spots in biodiversity science^8^.

These data gaps have direct consequences for conservation. More than half of the species classified as Data Deficient by the IUCN are predicted to be threatened with extinction, underscoring the urgency of understanding the distributions and environmental tolerances of species for which direct data are scarce^9,10^. Yet, precisely because these species have insufficient observations, they are routinely excluded from ecological syntheses, spatial prioritization exercises, and climate vulnerability assessments, thereby biasing our understanding of biodiversity patterns and the impacts of global change towards abundant, generalist, or otherwise data-rich species that may be at lower risk of declines than data-poor species.

Closing these gaps requires both expanded data collection and modeling approaches that can work with limited data. Expert-drawn range maps offer important general insights but are spatially too coarse for most applications, or are missing entirely^11,12^. Species distribution models (SDMs), parameterized with occurrence records and environmental predictors, are therefore the primary tool ecologists use to infer species’ environmental tolerances (their realized environmental niche) and to predict where species are likely to occur. SDMs now play a central role in conservation planning, climate risk assessment, and scenario analysis^13–15^. However, when fit to a single species with few records, any SDM will mischaracterize the niche and systematically over- or underpredict the distribution, because environmental and geographic space are insufficiently sampled^16–18^ (Fig. 1A). As a result, analyses often omit data-deficient species altogether, reinforcing existing knowledge gaps and limiting the inclusivity of conservation decision-making.

**Figure 1.**
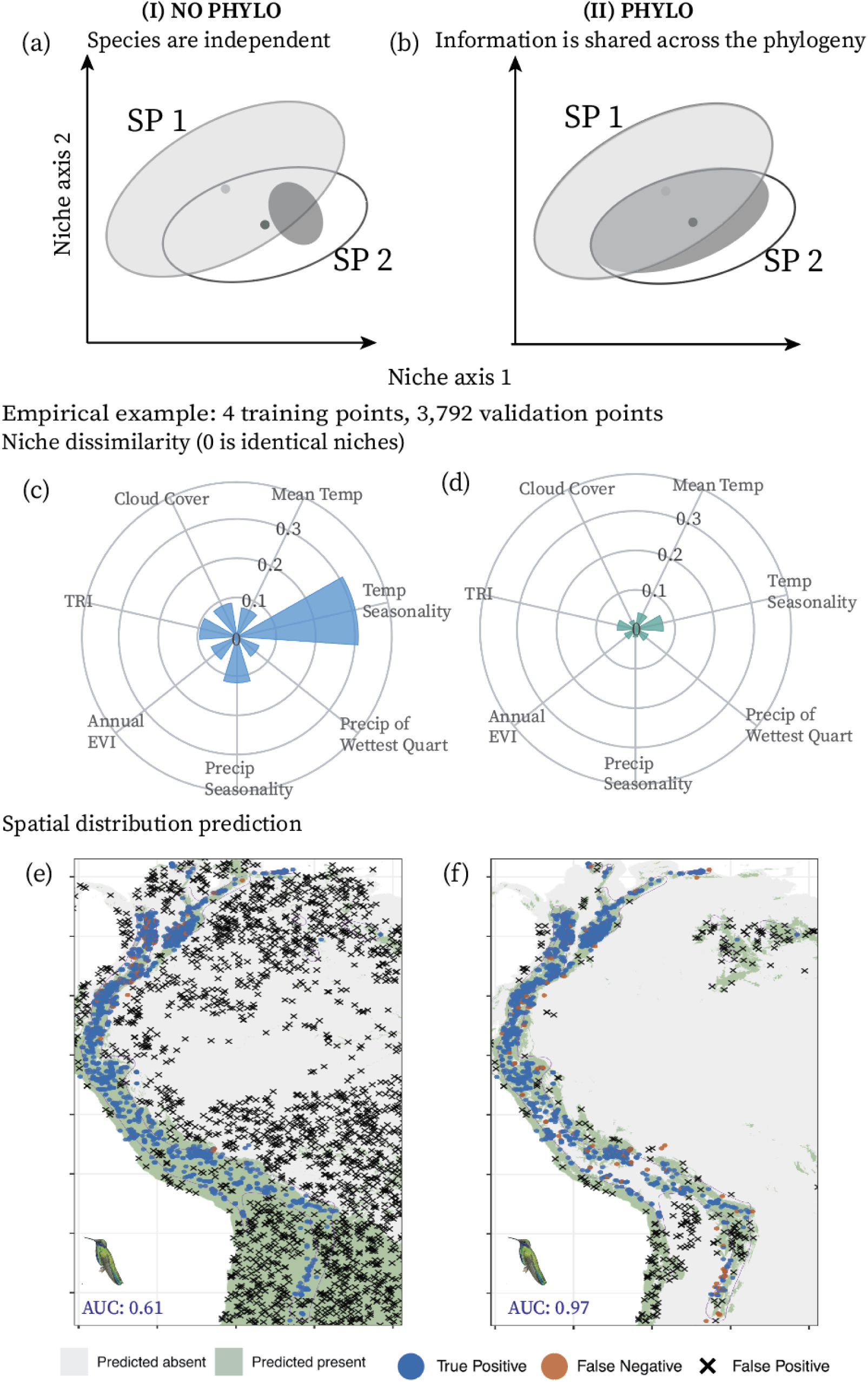
Phylogenetic information sharing improves species environmental niche and distribution estimates under data scarcity. (a–b) Conceptual illustration of niche estimation for a data-rich species (SP 1) and a data-deficient species (SP 2) when modeled independently (NOPHYLO), (a) versus when information is shared across the phylogeny (PHYLO), (b) which shrinks and shifts the data-deficient’s estimated niche toward biologically informed neighbors. (c–d) Empirical demonstration for Colibri coruscans when using only 4 randomly selected points (out of 3927 total) for training the model per-covariate niche dissimilarity between observed and predicted distributions (1 − density overlap; 0 = identical) is substantial under the non-phylogenetic model but minimal under the phylogenetic model. (e–f) Corresponding geographic predictions and classification of held-out occurrences as true positives, false negatives, and false positives. Sharing information across related species substantially improves both niche calibration and spatial predictive accuracy for this data-poor species.

Recent methodological developments have expanded the scope of SDMs by incorporating diverse data sources, including remote sensing products, effort-aware observation models, and hierarchical multi-species frameworks^19–21^. A particularly promising direction is to leverage phylogenetic relationships among species^22,23^. Closely related species often share ecological characteristics, suggesting that information from data-rich relatives can improve predictions for data-poor taxa^24–26^. Phylogenetically informed SDMs formalize this intuition by jointly modeling species’ niches, allowing information to be shared across evolutionary lineages rather than treating each species in isolation^23,27^ (Fig. 1B).

However, many existing phylogenetic SDMs rely on simplified assumptions about how niche similarity is structured across the tree of life, often imposing fixed relationships between niche similarity and evolutionary distance^22,28^. Such assumptions may underutilize the information embedded in phylogenetic structure or misrepresent how ecological niches vary across clades. Recent work introduced a flexible framework for modeling the evolution of *n*-dimensional environmental niches, allowing the strength and structure of niche similarity among species to be learned directly from the data rather than relying on *a priori* assumptions about niche similarity and phylogenetic distance^27^. That framework demonstrated how evolutionary relationships can be integrated with SDMs in a unified probabilistic model, enabling both ecological inference and evolutionary interpretation.

Here, we extend this approach to explicitly address data-deficient species, using phylogenetic relationships to estimate niches and distributions for species with few or no occurrence records. To accommodate variation in how ecological information is shared across the phylogeny, we model the evolutionary structure linking environmental niches separately within clades, allowing niche-similarity patterns to differ among lineages. We apply this framework (PHYLO) to 276 hummingbird species across the Americas. Hummingbirds are a widely studied radiation with strong phylogenetic structure and highly uneven data availability^29,30^, known for their tight coevolution with flowering plants and increasingly threatened by global change^31,32^. We compare PHYLO with an otherwise identical model that treats each species independently (NOPHYLO) in three steps. First, we ask whether borrowing strength through phylogeny improves niche and distribution estimates for data-poor species, by reducing species’ training records to as few as zero in simulations and real data; we expect PHYLO to outperform NOPHYLO most when records are few and phylogenetic signal is strong, with the two converging as data accumulate. Second, we ask whether PHYLO can accelerate distribution knowledge by refitting both models to the eBird records available in earlier periods (2003–2005 and 2003–2015); we expect PHYLO fit to these early, sparse data to predict more accurately than NOPHYLO and to more closely match the richness patterns that emerge with today’s full dataset. Third, we ask whether these gains matter for biodiversity and conservation assessment, by comparing predicted species richness, validated at well-surveyed sentinel sites, and the adequacy of species’ representation in protected areas as called for by Target 3 of the Kunming–Montreal Global Biodiversity Framework^33,34^; we expect PHYLO under limited data to recover much of the full-data richness pattern, and differences between models to shift species’ protection status even with full data.

## Results

### Improved niche and distribution predictions for data-poor species

Data scarcity is a major impediment to estimating species’ realized environmental niches and their downstream applications, such as spatial distribution predictions (Fig. 1). Mimicking a data-sparse species, we trained a model for the Sparkling violetear (*Colibri coruscans*) using only 4 occurrence records and held out 3,927 records for validation. A typical SDM delivers a multivariate environmental and geographic distribution prediction that poorly represents that of the full data (Fig. 1, left; AUC = 0.61). In contrast, the PHYLO model provides a much more accurate estimate. Beyond the same focal species records, it leverages occurrence information from closely related species and, in this clade, a strong phylogenetic signal (Fig. 1, right; for detailed results see Fig. S1). Overcoming the many false positive predictions of the non-phylogenetic model, the PHYLO prediction closely tracks the observed distribution (AUC = 0.97).

Extending this approach to all hummingbirds, we used simulations across a gradient of training sample sizes (Fig. 2). The PHYLO model showed substantially lower bias in recovering species’ environmental niche parameters than the NOPHYLO model, particularly when data were sparse (Fig. 2a). Notably, PHYLO produced near-zero-bias estimates even with zero species-specific training points, a regime in which NOPHYLO cannot be fit at all, by borrowing information entirely from the phylogeny; we confirm this empirically below (Fig. 2b). As training sample size increased, both models converged toward the true parameter values and the gap between them narrowed, closing almost entirely by ∼50 training points.

**Figure 2.**
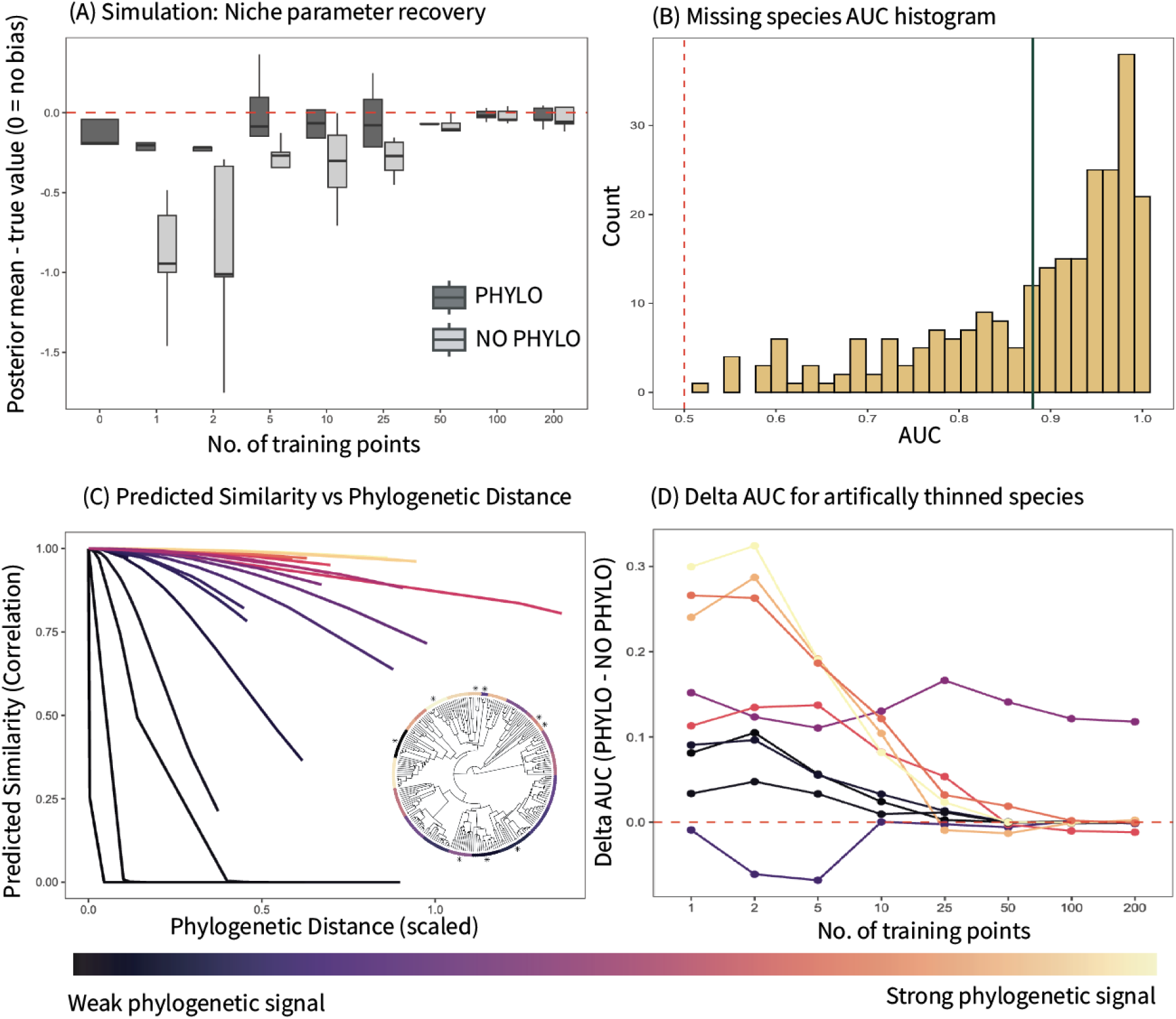
Phylogenetic borrowing reduces bias and improves predictive performance under data scarcity, including for species with no occurrence records. (A) In simulation, posterior mean niche estimates from the phylogenetically informed model (PHYLO) show consistently lower bias than the non-phylogenetic model (NO PHYLO) at low training sample sizes, with both converging to near-zero bias by ∼50 points. With zero training points, only PHYLO can produce estimates, which it does by borrowing information entirely from relatives. (B) Empirical AUC for species entirely excluded from training (n = 276) and predicted from phylogenetic borrowing alone, validated against all occurrence records for each species. Most species retain strong predictive accuracy (mean AUC ≈ 0.88, solid green line), well above chance (AUC = 0.5, dashed red line). NO PHYLO cannot make predictions for these species. (C) Species vary substantially in phylogenetic signal, that is, in how quickly predicted niche similarity decays with phylogenetic distance. The signal is color-coded from weak (dark) to strong (light) and mapped onto the phylogeny (inset); asterisks mark clades containing species with ≥250 occurrence points, the minimum required for the artificial thinning experiment. (D) For these artificially thinned species, ΔAUC (PHYLO − NO PHYLO) is generally largest for species with strong phylogenetic signal and few training points, and shrinks toward zero as training data accumulate. Error bars for this experiment are plotted in Figure S2.

The magnitude of this benefit is governed by the phylogenetic signal: species whose niche similarity decays slowly with phylogenetic distance offer substantially more information to borrow from close relatives than those whose similarity decays quickly (Fig. 2c). The model inferred a continuum of such evolutionary structure across the phylogeny, ranging from rapid divergence among close relatives to strong similarity maintained across large phylogenetic distances (Fig. 2c), suggesting considerable opportunity for borrowing strength: for many species, the niche of a poorly sampled taxon lies close to niche space already well characterized for its relatives. This relationship held in an independent experiment in which we artificially thinned the records of well-sampled species: the AUC advantage of PHYLO over NOPHYLO (ΔAUC) was generally positive and largest for species with strong phylogenetic signal, particularly at low training sample sizes, converging toward zero across all signal strengths as sample size increased (Fig. 2d). This advantage was retained even when accounting for uncertainty in each species’ ΔAUC estimate, though uncertainty was greater for species with weak phylogenetic signal (Fig. S2).

Notably, the PHYLO model can predict environmental niches and spatial distributions for species that lack occurrence data. We evaluated this by withholding each species entirely from training and validating its prediction against all of its occurrence records. Despite having no species-specific training data, most species retained strong predictive accuracy (mean AUC ≈ 0.88; Fig. 2b). Together, these results show that phylogenetic information adaptively improves niche and distribution estimation under data limitation, while converging toward species-specific estimates as data accumulate.

### Improved species distribution information

To illustrate the potential of the framework to accelerate the closing of ’Wallacean’ gaps in biodiversity distribution knowledge, we conducted two retrospective experiments (Fig. 3). We tracked the growth of the community science eBird dataset for hummingbirds over the past two decades, separating it into an early "extreme data-scarcity" regime (2003–2005), a "moderate data-scarcity" regime (2003–2015) and the current "full-data" regime (2003–2024) (Fig. 3a–c; records by species and regime in Supplementary Information). These regimes capture a gradient of data availability, and the extreme data-scarcity regime for hummingbirds represents many non-bird taxa today, for which a corresponding full-data regime lies far in the future.

**Figure 3.**
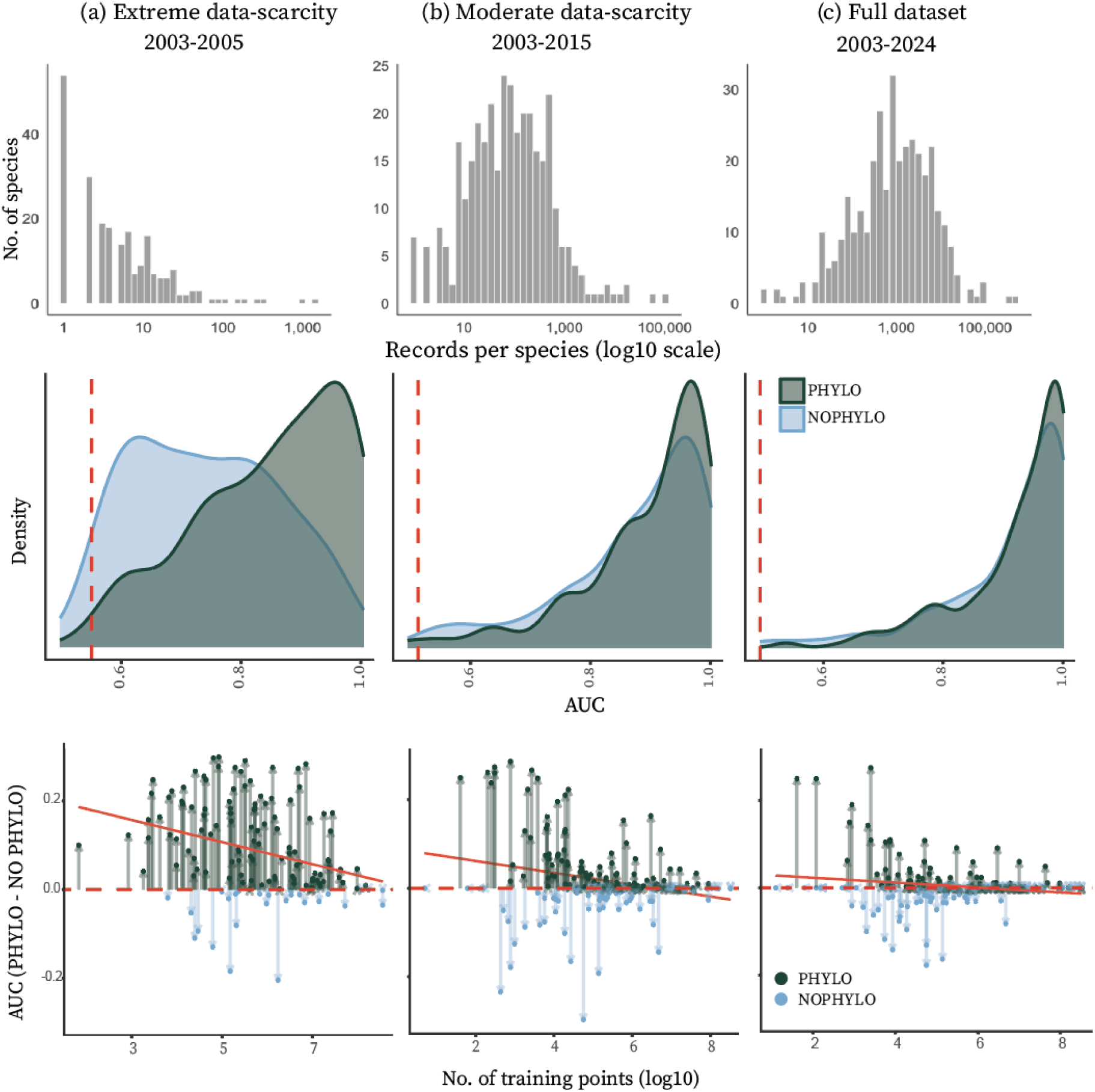
The phylogenetic advantage shrinks as temporal data coverage — and records per species — **increases**. (Top) Records per species available under three increasingly complete temporal windows, from extreme scarcity (2003–2005) to the full dataset (2003–2024). (Middle) AUC density shows PHYLO (teal) substantially outperforming NOPHYLO (blue) under extreme scarcity, with the gap narrowing as more data accumulate. (Bottom) Per-species AUC difference (PHYLO − NOPHYLO) declines with training sample size in all three windows, confirming that phylogenetic borrowing’s benefit is concentrated in genuinely data-poor regimes. The linear trend is represented by the solid orange line. For the number of occurrence records per species, per time period, see Supplementary Information.

Under extreme data scarcity (Fig. 3a), NOPHYLO’s predictive performance was poor, with many species showing AUC values near or below 0.5. In contrast, PHYLO shifted the entire performance distribution toward higher AUC values, reducing the prevalence of poorly predicted species. Performance differences were strongly related to training sample size, with species represented by fewer than approximately ten observations showing the largest gains from incorporating phylogenetic information. Under moderate data scarcity (Fig. 3b), predictive performance improved for both models, yet PHYLO continued to reduce the lower tail of the AUC distribution and provided consistent gains for species with limited data. Under the full-data regime (Fig. 3c), both models achieved high predictive performance and differences between them diminished. Across all regimes, ΔAUC declined consistently with training size, indicating that phylogenetic information is most valuable when empirical data are limited and provides diminishing returns as data accumulate. Sensitivity and specificity followed the same trends (Fig. S3), as did spatial-block cross-validation (Fig. S6).

This retrospective illustrates how phylogenetic information can accelerate species distribution knowledge, with the potential to fast-forward many data-limited taxa into data-moderate or better regimes today.

### Improved and updated knowledge for biodiversity and conservation

We find that the species-level gains in distribution information from PHYLO extend to key aggregate biodiversity patterns. Figure 4a shows an updated 1 km resolution prediction of hummingbird species richness, using an ensemble approach that leverages the full-data PHYLO and NOPHYLO predictions. Relative to this best-possible characterization using all currently available data, the extreme data-scarcity regime analyzed with NOPHYLO would have delivered a substantially different picture, with more fragmented spatial patterns, indicating limited ability to generalize from sparse observations (Fig. 4b). In contrast, the limited-data PHYLO model predicted the full-data patterns with minimal deviation. This strong fit, especially at more species-rich locations, is confirmed by validation across 215 highly sampled locations (Fig. S4) and a subset controlled for asymptotic richness (Fig. S5).

**Figure 4.**
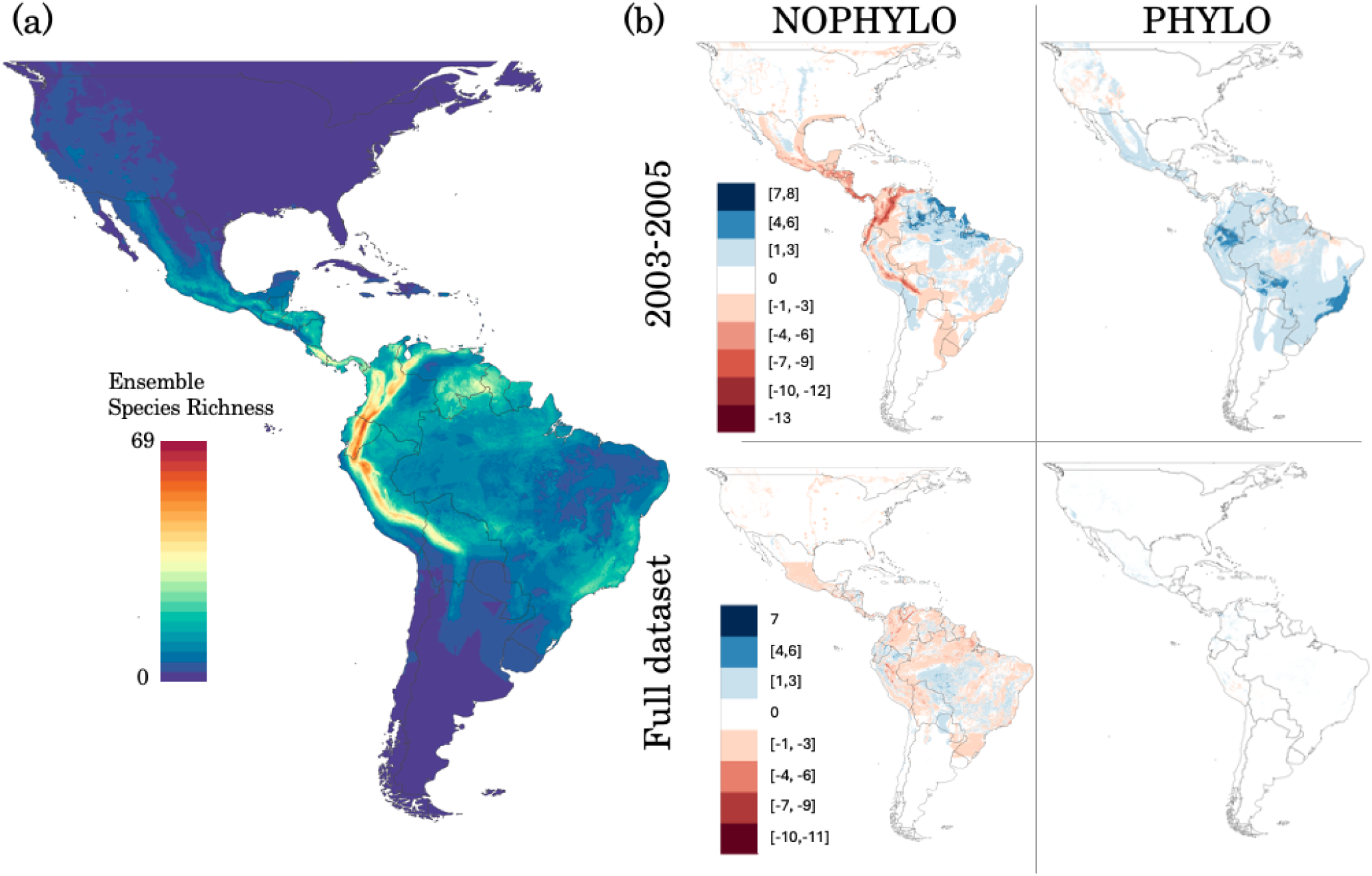
Predicted richness through time across the Americas. (a) Total predicted hummingbird species richness based on the full-data regime and an xy ensemble approach. (b) Richness bias (predicted − observed) for NOPHYLO (left) versus PHYLO (right), computed under the full-data regime and under extreme data scarcity (2003–2005 only, bottom). NOPHYLO shows substantial overprediction along the Central American/Andean corridor and underprediction in the Amazon basin under both scenarios. PHYLO shows minimal bias under extreme scarcity. Points mark well-sampled sites used for further validation; for validation results see Fig. S4 and Fig. S5.

Under the full-data regime, PHYLO also matched the final ensemble patterns most closely, and the two models’ predictions generally converged, with differences approaching zero over most regions (Fig. 4b). This convergence provides critical validation: phylogenetic structure improves inference when data are sparse but does not introduce spurious differences once the empirical signal is sufficient. Together, these results show that phylogenetic information stabilizes spatial prediction during the early, data-limited phases of monitoring and naturally recedes as observation density increases, mirroring conditions faced by many data-deficient taxa today.

Beyond enabling the inclusion of data-limited species that would otherwise be left out, PHYLO affects conservation assessment even with all currently available data. The conservation analyses below compare PHYLO and NOPHYLO under the full-data regime. Across protected areas in Colombia and Venezuela, PHYLO frequently predicted higher hummingbird richness than NOPHYLO, particularly in Venezuela, where data-deficient species are concentrated (Fig. 5a–b; Fig. S7). Species Protection Scores (SPS) shifted in both directions but more often upward: PHYLO predicted higher scores for 87 species and lower scores for 62 (Fig. 5c–d). Two IUCN-threatened species rank among the 20 largest changes. The Endangered *Coeligena orina*, a Colombian endemic with only 36 eBird records, gained protection under PHYLO (SPS 0.10 to 0.17), which predicts its presence in Paramillo National Natural Park, where NOPHYLO did not (Fig. 5a). In contrast, the SPS of the Endangered *Taphrolesbia griseiventris* declined slightly (0.12 to 0.11). Across all nine threatened species modeled, SPS changed little for five species and declined modestly for three (Table S1). By refining where species, and especially data-poor species, are predicted to occur, phylogenetically informed models give a clearer picture of which species are adequately protected and where conservation gaps remain.

**Figure 5.**
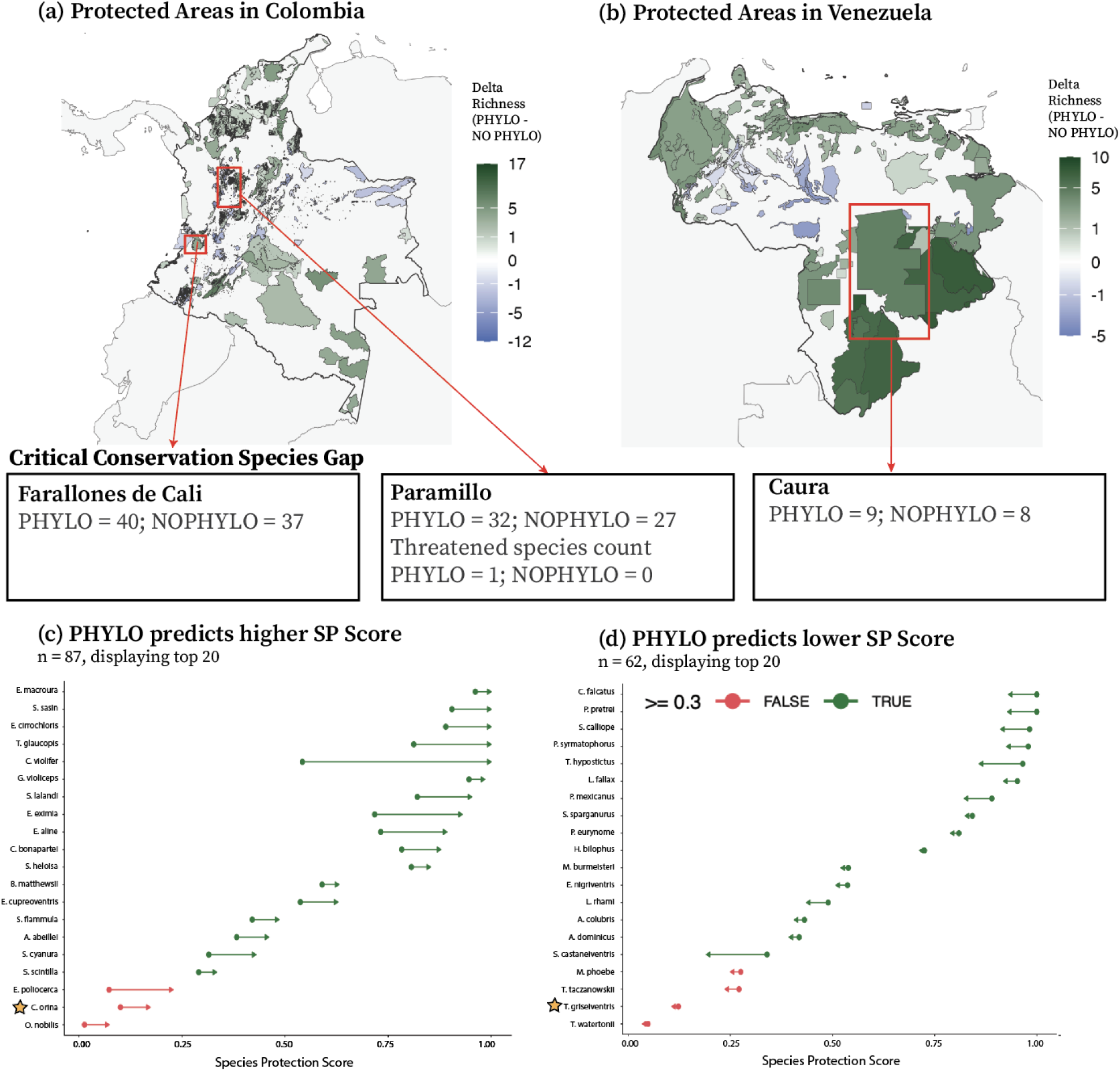
Phylogenetic borrowing shifts present-day (full data) species-level protection assessments, with concrete consequences for specific reserves. (a–b) Difference in predicted hummingbird species richness (PHYLO − NOPHYLO) within protected areas in Colombia (a) and Venezuela (b); green indicates more species predicted under PHYLO, blue fewer. Three reserves are highlighted: Farallones de Cali and Paramillo (Colombia) and Caura (Venezuela). For each, boxes show the number of predicted species with low protection (SP score < 0.3) under PHYLO and NOPHYLO; for Paramillo, this also includes an IUCN-threatened species. In all three reserves, PHYLO identifies more poorly protected species than NOPHYLO, surfacing conservation gaps the non-phylogenetic model misses. (c–d) Per-species Species Protection (SP) scores, the fraction of a species’ predicted range within protected areas, under both models, for species where PHYLO predicts higher protection (c; n = 87, top 20 shown) and where NOPHYLO predicts higher protection (d; n = 62, top 20 shown). The remaining species (n = 125) are tied. Color indicates whether the higher of the two scores meets the 0.3 protection threshold (green) or not (red). Species with stars (*C. orina, T. griseiventris*) are IUCN-threatened. The full dumbbell plot for all species is in the Supplementary Information, and a table with threatened species status and difference in SPS is in Table S1.

## Discussion

A central challenge in ecology and conservation is that the species most in need of inference- those that are rare, range-restricted, or poorly sampled- are precisely those for which standard modeling approaches perform least reliably^17,35,36^. Our results demonstrate that explicitly incorporating evolutionary relationships into species distribution modeling provides a principled way to improve niche estimation under data scarcity, while remaining consistent with conventional models when data are abundant. Across multiple validation settings, phylogenetically informed models consistently improved predictive performance for data-deficient species, with benefits diminishing as empirical data accumulated. These gains affect conservation assessment, shifting species’ protection scores and changing how many poorly protected and threatened species were contained in a given reserve or national park.

The success of this approach rests on a core eco-evolutionary principle: species are not statistically independent units; rather, they retain aspects of their environmental niches through speciation. Closely related species are therefore expected to exhibit correlated environmental responses (even if they do not co-occur in geographic space, as is often the case in allopatric speciation), though the strength of this similarity can vary widely across clades and traits^37^. Crucially, our framework does not assume a relationship between niche similarity and phylogenetic distance. Instead, it explicitly estimates similarity among species before information sharing, ensuring that borrowing strength is data-driven rather than imposed. As a result, it can account for multiple evolutionary regimes, as shown in Sharma *et al.*^27^. This step is essential for accurate information transfer across species.

The value of phylogenetic information becomes most apparent when viewed over time. In retrospective and artificially thinned experiments that emulate earlier stages of biodiversity monitoring, phylogenetically informed models outperform non-phylogenetic alternatives for a larger fraction of species and more closely recover full-data richness patterns. In this sense, hummingbirds several decades ago provide a close analog to many other taxonomic groups and clades today, for which data availability remains sparse and uneven. These differences carry through to conservation assessment. Model choice shifted species’ protection scores in both directions and revealed gaps within individual reserves that the non-phylogenetic model missed, with the largest gains in predicted richness where data-deficient species are concentrated. Protected-area evaluations and gap analyses built on single-species models may therefore misjudge protection for precisely the species we know least about, many of which are likely threatened^9^. Existing biodiversity data, when structured by evolutionary relationships, can strengthen both spatial inference and conservation assessment for poorly sampled taxa without requiring immediate increases in sampling effort.

Limitations of the current work point to important directions for future research. First, our model assumes stationary covariance structures across the phylogeny to represent niche similarity. Real evolutionary processes may involve asymmetric divergence, rate heterogeneity, or shifts in adaptive optima that a single stationary structure cannot capture. Extending this framework to accommodate multiple evolutionary regimes or state-dependent patterns of niche evolution would better reflect the complexity of ecological diversification observed across clades^38,39^. Second, the models presented here focus on abiotic realized environmental niches. Species distributions are also shaped by biotic interactions, historical contingencies, and dispersal limitations, which may themselves exhibit phylogenetic structure. In this study, we use expert range maps as a pragmatic proxy for these constraints; however, static expert ranges may limit inference about how global change reshapes distributions through time. Integrating explicit representations of biotic interactions or dispersal processes would broaden the applicability of phylogenetically informed SDMs to community-level prediction and assemblage dynamics^40,41^. Finally, our approach does not explicitly propagate uncertainty in phylogenetic reconstruction. In clades where evolutionary relationships are poorly resolved, uncertainty in topology or branch lengths could influence niche inference, motivating future work that integrates ensemble or joint treatments of phylogenetic uncertainty^42^.

### Conclusions

Most species on Earth remain too data-deficient for standard species distribution modeling. As biodiversity science confronts persistent and uneven data shortfalls, modeling frameworks that explicitly incorporate evolutionary relationships offer a scalable, principled pathway to extend spatial inference to the understudied majority of life^8^. While no statistical approach can replace targeted field surveys or sustained biodiversity monitoring, phylogenetically informed models can meaningfully supplement data collection by extracting additional information from existing datasets. By enabling data-deficient and often threatened species to be incorporated into spatial prediction and conservation assessment, this framework expands biodiversity inference beyond the well-sampled minority. Because data-deficient species are disproportionately likely to be of conservation concern, improvements in predictive accuracy for these taxa propagate directly into downstream analyses, including climate exposure assessments, protected-area evaluations, and forecasts of future range change^43–46^.

Taken together, our results show that embedding species distribution modeling within an explicit evolutionary framework provides a robust, flexible response to one of biodiversity science’s most persistent challenges: inference under data scarcity. Phylogenetically informed SDMs stabilize niche estimation when empirical data are sparse, while naturally converging toward conventional, data-driven predictions as information accumulates. As biodiversity monitoring continues to expand unevenly across taxa and regions, such approaches will be essential for developing more inclusive, transparent, and forward-looking representations of species distributions.

## Online Methods

### Modeling framework - Poisson point process phylogenetic SDM

Species distribution models typically estimate species–environment relationships independently, limiting their reliability for taxa with sparse occurrence data. We extend these models with a probabilistic framework designed to remain robust in the presence of data deficiency.

Our approach extends the modeling framework in Sharma *et al.*^27^, which demonstrated that environmental niches can be modeled jointly across species by linking SDM parameters to macroevolutionary models. Their framework showed that the covariance structure of environmental responses can be represented as a latent Gaussian process across the phylogeny, with kernel parameters directly interpretable in terms of evolutionary processes such as the Ornstein–Uhlenbeck model.

Here, we adapt that framework to a multi-species Poisson point process model (PPPM) with a latent phylogenetic GP. PPPMs compare environmental conditions at locations where a species is detected with those at background (or quadrature) locations within a defined spatial domain, yielding estimates of the relative occurrence rate (ROR)^47^. The ROR reflects the intensity of species’ use across the landscape and integrates to 1 over the domain. To generate background points, we defined the modeling domain as the union of the expert range map and the occurrence points for each species. Within this domain, we generated background points uniformly across the grid. Presence points had a buffer around them that masked that area from the region where background points could be generated, avoiding overlap between presence and background points in a given cell.

We employ a squared-exponential GP kernel to impose phylogenetic structure on the niche parameters, enabling related species to share information while retaining full uncertainty propagation. To reduce overprediction in tropical systems, where abiotic factors often underdetermine range boundaries, we include an expert-informed range offset, following^48^, as a proxy for unmeasured biotic and ecological constraints. We used a logistic function with maximum value L = 1 and curvature K = 0.0002. We used the output of this logistic function as the model’s offset. The model details are expanded on in the Supplementary Information.

To isolate the phylogenetic GP’s contribution, we compare the PHYLO model with an otherwise identical NO-PHYLO model that lacks phylogenetic structure. We implemented all models in STAN^49^, and we performed analyses in R^50^.

### Simulation framework for testing the borrowing strength approach

Simulation framework for testing the borrowing strength approach. To test whether borrowing strength through the phylogeny recovers the niche parameters of a data-deficient species, we simulated data with known niche parameters. We simulated an ultrametric phylogeny of six species under a pure-birth (Yule) process with no extinction, using the R package ape^51^. For each of two environmental covariates, mean annual temperature and annual precipitation from CHELSA^52^, we drew species’ true niche parameters (β coefficients) from the same phylogenetic Gaussian process used in the PHYLO model, with a squared-exponential kernel over patristic distances (amplitude α = 1, length-scale ρ = 2). For each of five random seeds, we sampled 200 sites, generated continuous responses from a Gaussian linear model with residual standard deviation 1, and split the sites 70/30 into training and testing sets. To isolate how information is shared through the phylogenetic prior, the simulation uses a Gaussian response rather than the presence–background likelihood of the empirical model. We then made one focal species data-deficient by retaining 0, 1, 2, 5, 10, 25, 50, 100, or all of its training observations, while the other five species kept their full data. At each level, we fitted phylogenetic and non-phylogenetic versions of the model and measured bias as the posterior mean minus the true niche parameter of the focal species. With zero observations, the focal species was removed from training, and its niche was estimated by conditional prediction from its relatives; NOPHYLO cannot produce an estimate in this case. Full details, including priors and sampler settings, are given in the Supplementary Information.

### Empirical data

We modeled distributions for 276 hummingbird species from North and South America. We obtained occurrence records from eBird^53,54^, restricted to complete checklists collected between 2003 and 2024, and annotated them with search effort (duration, distance, number of observers). We aggregated checklists for each species within a given 1 km × 1 km cell into counts and effort to produce a cell-level analysis.. Each detection was linked to a suite of environmental predictors, including ten climatic variables from BioClim^52^ and remotely sensed variables: mean annual temperature (with quadratic term), temperature seasonality, precipitation seasonality, mean precipitation (with quadratic term), cloud cover (WorldClim^55^), elevation and terrain roughness (EarthEnv^56^), enhanced vegetation index (MODIS^57^), and aggregated eBird effort covariates.

Phylogenetic relationships were drawn from the McGuire *et al.*^29^ time-calibrated hummingbird phylogeny. Species names were harmonized to the IOC World Bird List v15.1. Expert range maps were obtained from^44,58^. To prevent overly strong global evolutionary constraints, we subdivided the phylogeny at 10-Myr intervals, yielding ∼30 clades (3–32 species each). We fit models independently within each clade, allowing different evolutionary patterns of niche conservatism or divergence across hummingbird lineages.

### Experiments to test the robustness of the phylogenetic model on data-deficient species

*(1) Full-data performance.* We fit the PHYLO and NOPHYLO models to the complete dataset to evaluate baseline predictive performance. We computed AUC, sensitivity, and specificity under two evaluation schemes: (a) a random 70/30 train–test split, and (b) spatial blocks, with 30% of blocks withheld for testing.
*(2) Artificial thinning.* To assess robustness under varying levels of data deficiency, we iteratively reduced each species’ occurrences to 0, 1, 2, 5, 10, 25, 50, 100, and 200 points. We used the remaining records for testing. We replicated each thinning level five times. Species lacking sufficient total detections to allocate ≥30% to testing were excluded from that thinning level. We evaluated all 276 species under 0 occurrences.
*(3) Temporal thinning.* Because eBird data density increases sharply over time, we simulated historical data scarcity by thinning each species to the number of records available in two early time windows: 2003–2005 (extremely data-limited) and 2003–2015 (moderately data-limited). These represent realistic levels of information available during early phases of eBird data accumulation. The number of records available per species for each temporal period is provided in the Supplementary Information.
*(4) Case of zero training records.* To evaluate the limiting case of data deficiency, we excluded each species entirely from model training (removing all occurrence records while retaining it in the phylogeny) and generated predictions using conditional prediction alone (see Supplementary). Because NOPHYLO has no mechanism to share information across species, it cannot produce a prediction under this condition; this experiment therefore evaluates PHYLO only, using the same held-out test records used elsewhere. We repeated this experiment for all species with sufficient held-out data to compute a reliable AUC.
*(5) Richness evaluation.* For each species and model, we converted posterior-mean predictions into a relative occurrence rate (0–1) within the species’ expert-range bounding box (widened by 2°, with a soft expert-range mask), and then into binary range maps using the threshold that maximizes the sum of sensitivity and specificity at held-out test records. We built an ensemble in which each species was represented by the binary map from the model with the highest held-out AUC (PHYLO, PHYLO conditional prediction, or NOPHYLO). We calculated richness as the cell-wise sum of binary maps for the ensemble, PHYLO, and NOPHYLO, including conditional predictions for species lacking data only in the ensemble and PHYLO maps. We then mapped the difference in species counts between the ensemble and each single-model map for each data regime.
*(6) Sentinel sites.* To validate model-based richness predictions, we compared them with observed hummingbird richness at well-surveyed sentinel sites built from eBird checklists collected across South America between 2002 and 2023. To avoid non-independent sites, we overlaid a 100 × 100 km grid in an equal-area azimuthal projection centered on South America and, within each cell, selected the locality with the most checklists, retaining it only if it had at least 50 checklists (215 candidate sites). To further ensure complete sampling of hummingbird richness, we restricted these to 32 sites using three filters: observed richness reaching at least 90% of the asymptote of a fitted Michaelis–Menten species accumulation curve, with an asymptote of at least five species; agreement among four non-parametric richness estimators (Chao, first- and second-order jackknife, and bootstrap; coefficient of variation < 0.15); and a minimum separation of 400 km between sites to reduce spatial autocorrelation. Richness calculations used the vegan package in R (version 2.6-6.1^59^)
*(7) Conservation Analysis.* We assessed the conservation implications of model choice under the full-data regime using species protection scores (SPS)^33^, which are the proportion of a species’ predicted range that falls within protected areas, divided by a conservation target that scales with the species’ range size, and capped at 1 (a score of 1 means the target is fully met). For each species, under each model (PHYLO and NOPHYLO), we converted the predicted relative occurrence rate into a binary range map. We intersected each species’ binary predicted range with the boundaries of terrestrial protected areas from the World Database on Protected Areas (WDPA, downloaded January 2026)^60^. For each protected area, we also computed the number of species with low SPS (defined as SPS < 0.3) predicted to be present within that reserve. We computed these counts separately under PHYLO and NOPHYLO to compare how model choice affects the number of poorly protected species identified within a given reserve.

## Notes

### Competing Interest Statement

The authors have declared no competing interest.

