## Supplementary Information for "Borrowing strength from relatives improves niche and distribution estimates for data-poor species"

### Supplementary material

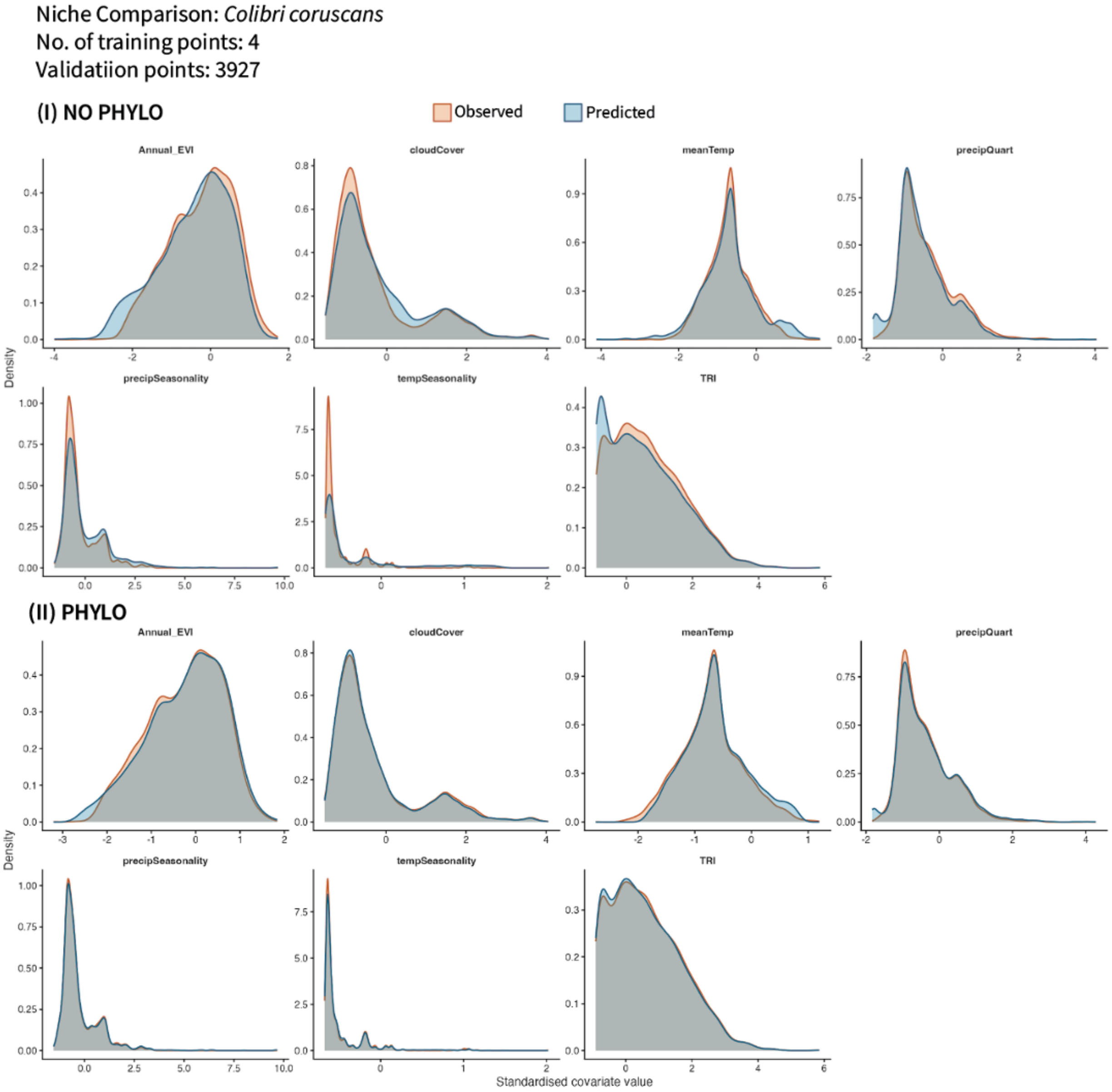



**Figure S1. Marginal covariate distributions match closely between observed occurrences and model-predicted presence, even under extreme data scarcity.** For *Colibri coruscans* (4 training points, 3,927 validation points), predicted-presence density (blue) closely tracks the observed occurrence density (orange) across all seven environmental covariates under both the non-phylogenetic (I) and phylogenetic (II) models. The phylogenetic model (II) shows tighter agreement between observed and predicted distributions - particularly for cloudCover, meanTemp, and TRI - consistent with its higher spatial AUC in Figure 1, indicating that its improved discrimination reflects genuinely better-calibrated environmental niche estimates rather than a shift in a single dominant covariate.

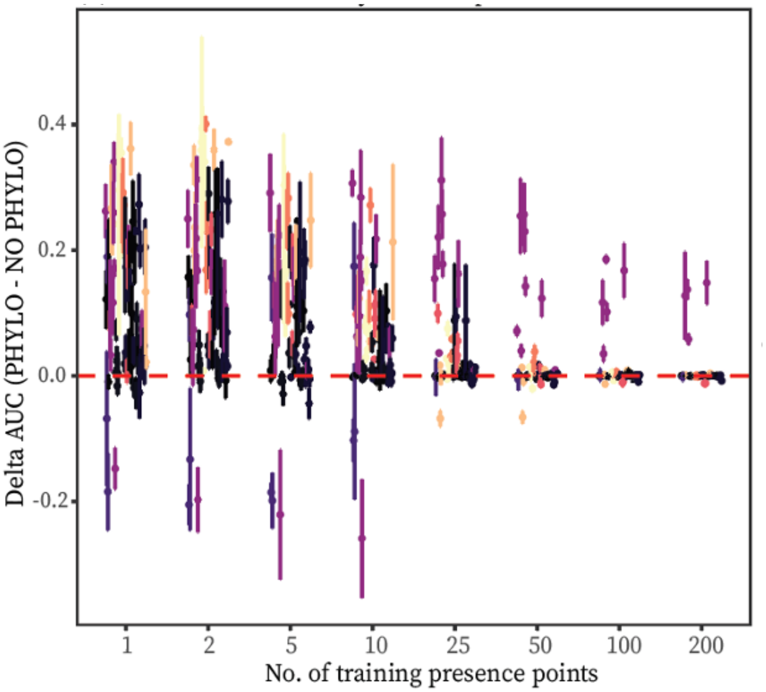



**Figure S2.(A) Same delta-AUC comparison as Figure 2D, with error bars showing uncertainty around each species' estimate across training sample sizes; points are colored by phylogenetic signal strength as in Figure 2C-D.** The advantage of the phylogenetic model is consistently positive at low sample sizes but carries substantial uncertainty, particularly for species with weak phylogenetic signal.

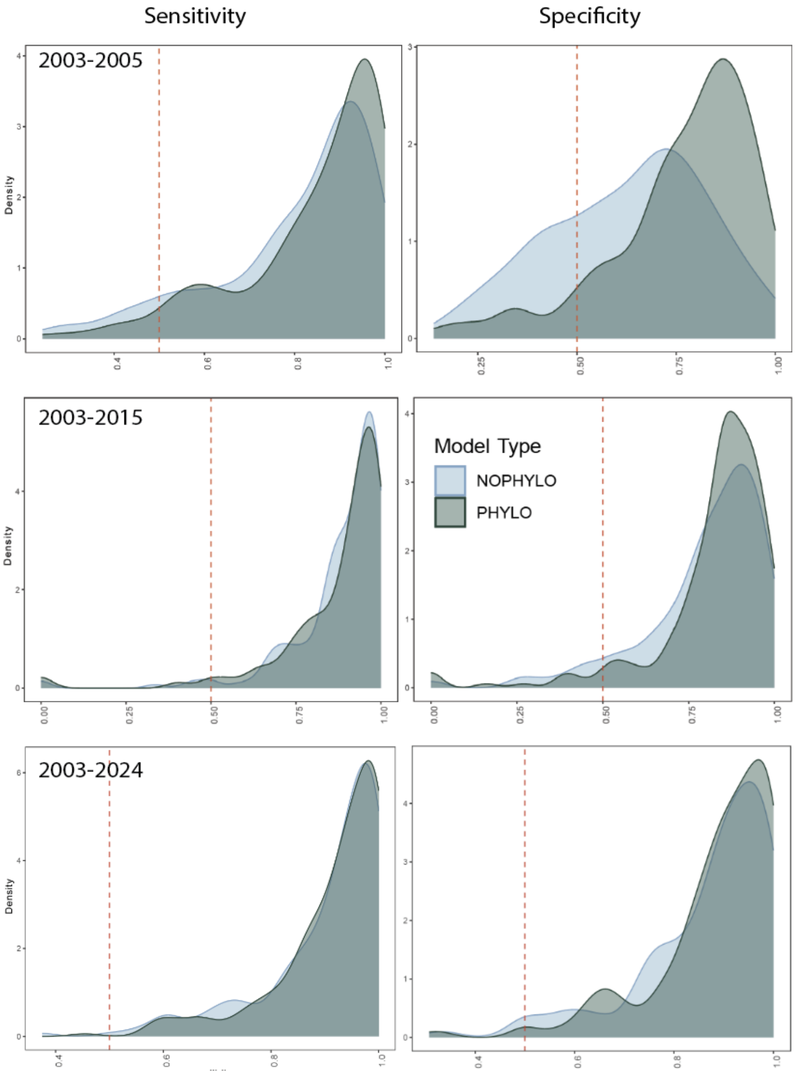


**Figure S3:** Sensitivity and specificity of phylogenetic and non-phylogenetic models across historical data regimes. Distributions of sensitivity (left column) and specificity (right column) for phylogenetically informed (PHYLO; dark green) and non-phylogenetic (NOPHYLO; light blue) species distribution models under three data-availability regimes corresponding to the temporal experiment in Fig. 4: early monitoring years (2003–2005), intermediate coverage (2003–2015), and the full dataset (2003–2024). Vertical dashed lines indicate a reference value of 0.5. Under extreme data scarcity, PHYLO models exhibit higher sensitivity and specificity relative to non-phylogenetic models, indicating improved detection of presences and reduction of false positives when training data are sparse. As data availability increases, both sensitivity and specificity improve for both model types, and differences between models diminish. By the present-day dataset, performance distributions largely overlap, demonstrating convergence between phylogenetic and non-phylogenetic models as empirical information becomes sufficient.

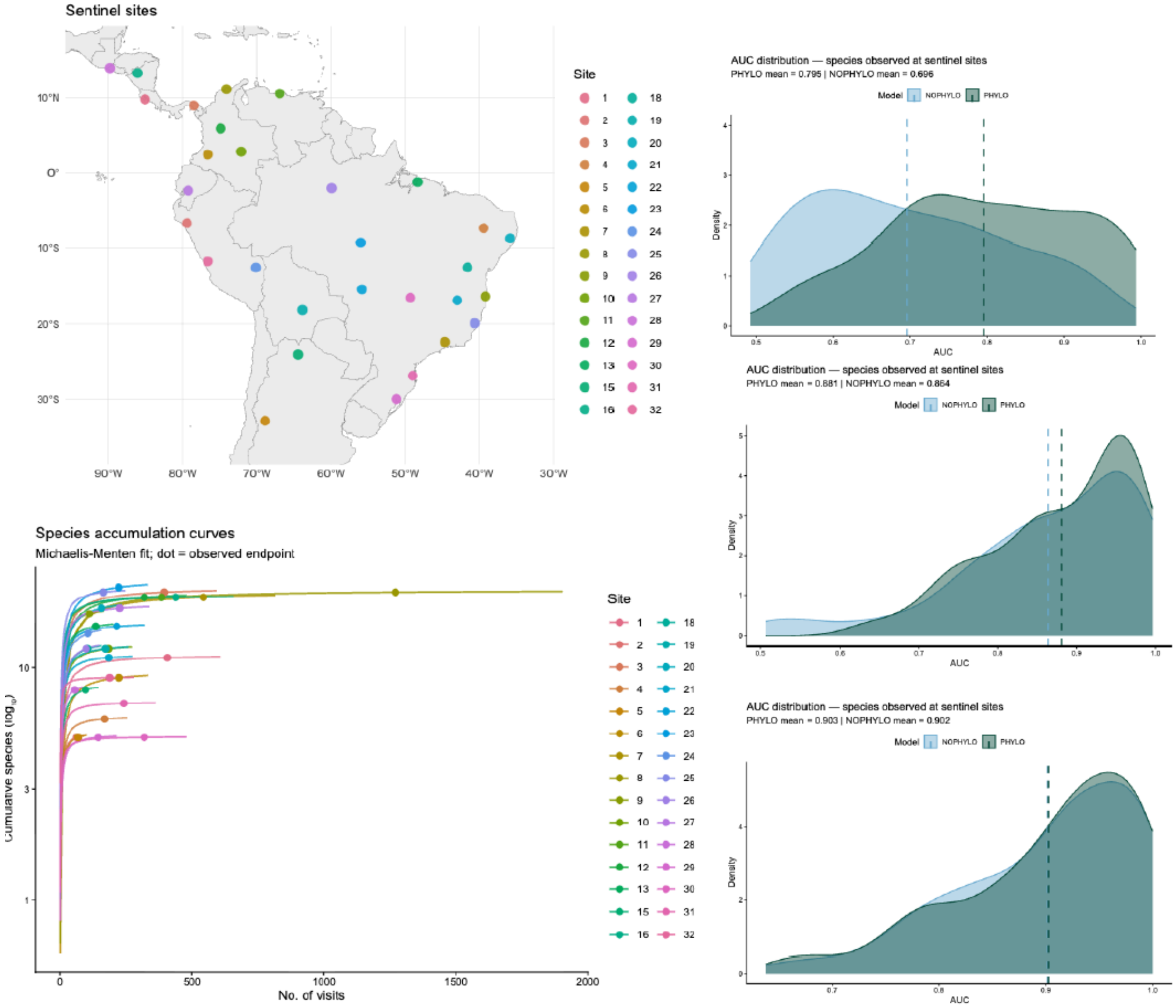



**Figure S4: Richness-controlled sentinel site selection and predictive performance of phylogenetic and non-phylogenetic models at intensively sampled locations. (Top left)** Geographic distribution of sentinel sites across South America, identified as the most-visited eBird locality within each 100km grid cell and retained after applying strict quality filters: minimum 50 visits, observed richness ≥90% of the Michaelis-Menten asymptote, and asymptotic richness ≥5 species. These sites are selected from the 215 candidate sentinel sites **(Bottom left)** Species accumulation curves for each sentinel site, fitted with Michaelis-Menten models (solid lines); dots mark the observed endpoint (actual number of visits and species detected). The near-horizontal trajectory of most curves at their observed endpoint confirms that species detectability is largely saturated at these locations, supporting their use as empirical richness benchmarks. **(Right)** Distributions of AUC values for PHYLO (dark) and NOPHYLO (light) models evaluated against species detected at sentinel sites, under three data regimes: early scarcity (2003–2005, top), moderate scarcity (2003–2015, middle), and the full dataset (2003–2024, bottom)

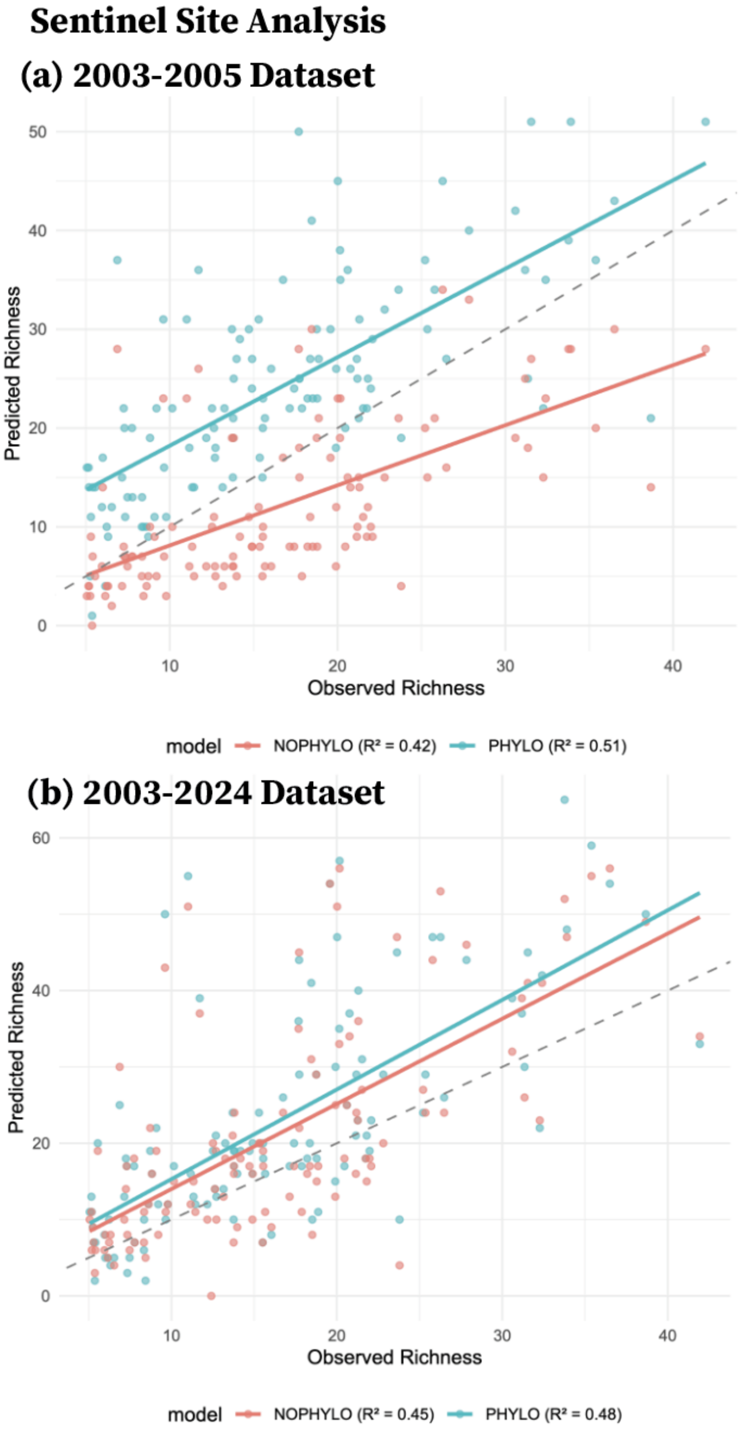


Figure S5: Observed versus predicted species richness at all candidate sentinel sites. Predicted richness from models with (PHYLO) and without (NOPHYLO) phylogenetic information is compared against observed richness for (a) the 2003-2005 dataset and (b) the 2003-2024 dataset. Each point is a sentinel site, solid lines are linear fits for each model, and the dashed line is the 1:1 relationship. Sentinel sites were eBird sites that met all of the following criteria: (i) a minimum of 50 visits; (ii) a largely flattened species accumulation curve, defined as observed richness reaching at least 90% of the estimated asymptote of a fitted Michaelis-Menten curve; and (iii) more than 5 observed species, to ensure meaningful richness. PHYLO explained more variance than NOPHYLO in both datasets ($R^2 = 0.51$ vs. $0.42$ in a; $R^2 = 0.48$ vs. $0.45$ in b), with a smaller gap in the longer dataset.

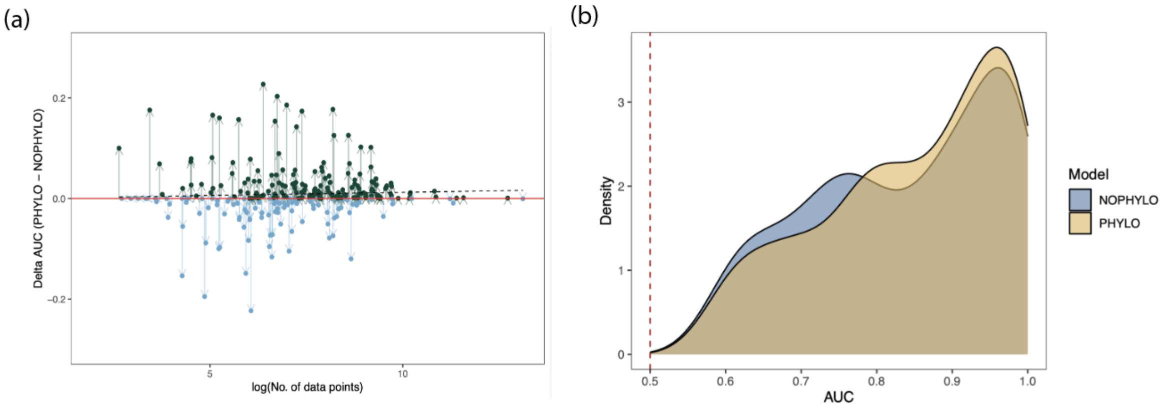


**Figure S6. Predictive performance of PHYLO and NOPHYLO under the full dataset, evaluated with spatial-block cross-validation.** (a) Per-species difference in AUC (PHYLO − NOPHYLO) against the log number of occurrence points ($n = 266$ species). Green points indicate species for which PHYLO outperforms NOPHYLO and blue points the reverse; the red line marks no difference. The black line and grey band show a linear fit and its 95% confidence interval. $\Delta$AUC shows no relationship with sample size (slope = 0.0018 per log unit, $p = 0.34$). (b) Distributions of AUC for PHYLO (yellow) and NOPHYLO (blue), averaged across spatial-block folds, shown as smoothed density curves. The dashed red line marks chance performance (AUC = 0.5). PHYLO shows slightly more mass at high AUC values, but the two distributions largely overlap, consistent with convergence between models when data are abundant.

**Table S1. IUCN-threatened hummingbird species included in the analysis.** For each species, the table gives IUCN Red List status (VU, Vulnerable; EN, Endangered; CR, Critically Endangered), geographic range, and whether the species occurs in the Colombian and Venezuelan protected-area analysis (Fig. 5a–b), expert range size ($km^2$), number of eBird occurrence records, and Species Protection Scores (SPS) under PHYLO and NOPHYLO. SPS is the proportion of a species’ predicted range within protected areas divided by a conservation target that scales with range size, capped at 1 (following the Map of Life Species Protection Index [ref]). Values are from the full-data spatial-block cross-validation, fold 1.

**Modelled threatened (VU/EN/CR) hummingbirds**

| Species | Status | Range | In COL/VEN PA table | Expert range (km2) | eBird points | SPS PHYLO | SPS NOPHYLO |
| --- | --- | --- | --- | --- | --- | --- | --- |
| Coeligena orina | EN | Colombia | yes | 79 | 36 | 0.173 | 0.101 |
| Anthocephala floriceps | VU | Colombia | yes | 22,896 | 268 | 0.448 | 0.448 |
| Coeligena prunellei | VU | Colombia | yes | 12,455 | 466 | 0.342 | 0.341 |
| Sephanoides fernandensis | CR | Juan Fernandez Is., Chile | | 121 | 7 | 0.444 | 0.444 |
| Eriocnemis nigrivestis | EN | NW Ecuador | | 80 | 84 | 0.031 | 0.032 |
| Eupherusa cyanophrys | EN | Oaxaca, Mexico | | 11,712 | 316 | 0.023 | 0.034 |
| Taphrolesbia griseiventris | EN | N Peru | | 31,000 | 81 | 0.107 | 0.123 |
| Thalurania watertonii | EN | NE Brazil | | 32,418 | 72 | 0.035 | 0.049 |
| Metallura baroni | VU | S Ecuador | | 488 | 304 | 0.146 | 0.143 |

SPS = protected share of predicted range / range–size conservation target (MOL SPI), capped at 1.
Range column from general knowledge; all other values from project files.

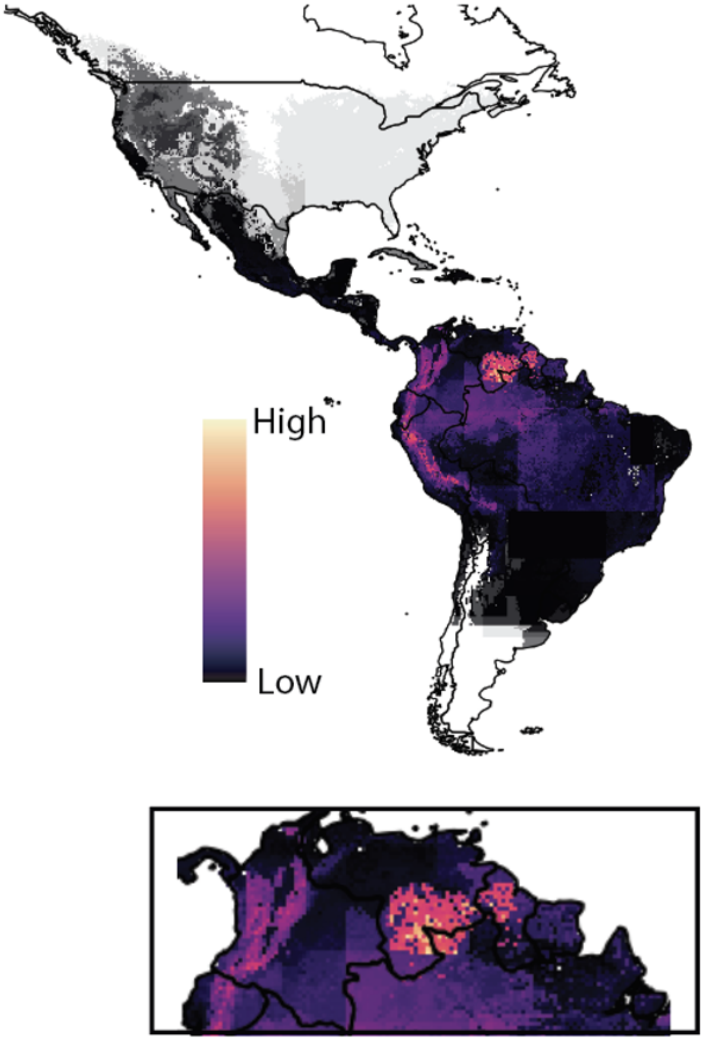


**Figure S7:** Ensemble richness weighted by species-level data deficiency, in which species with fewer training occurrences contribute more strongly, highlighting regions where sparsely sampled taxa dominate biodiversity

### PHYLO scores higher: 87 species (page 1 of 2)

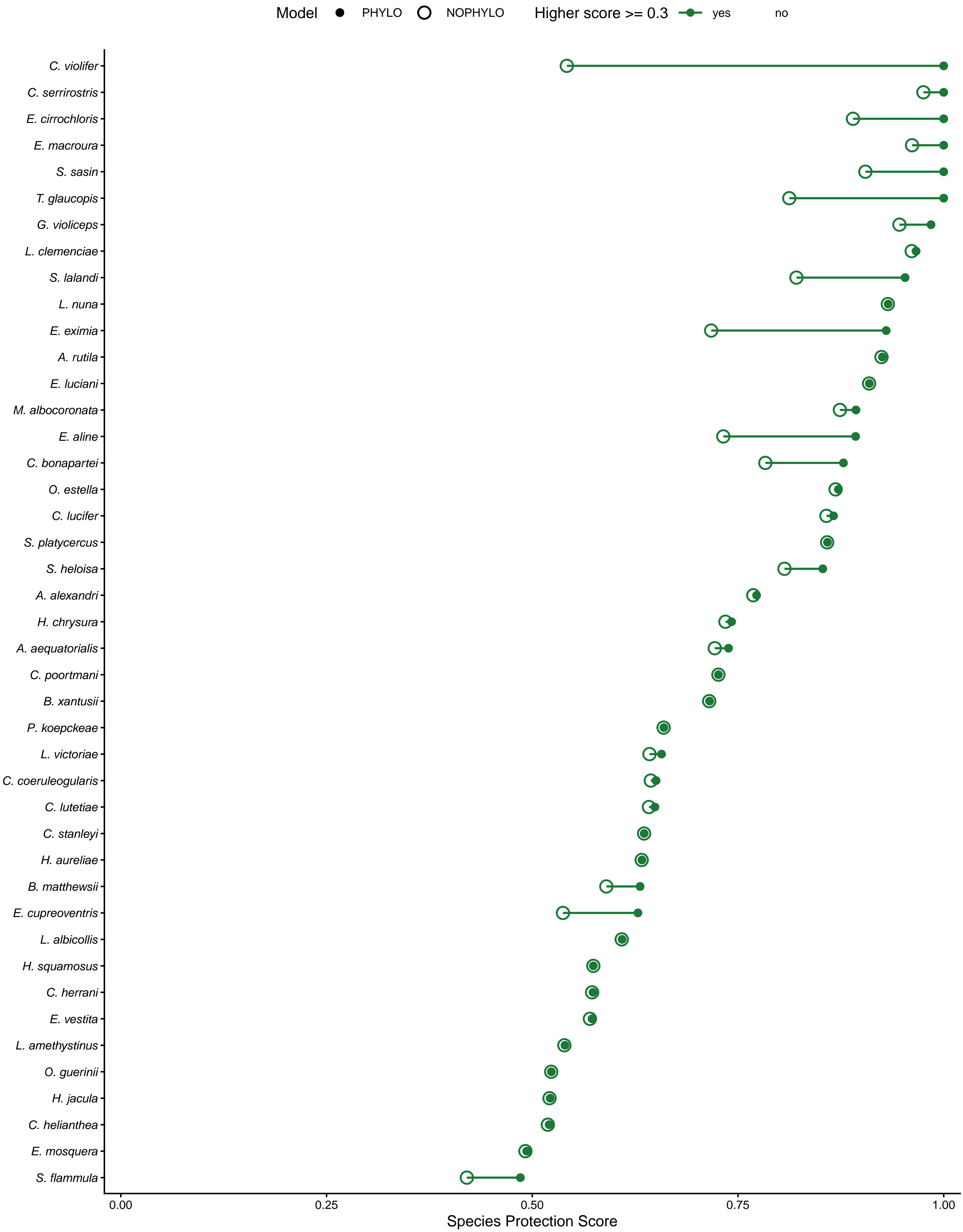

**PHYLO scores higher: 87 species (page 2 of 2)**

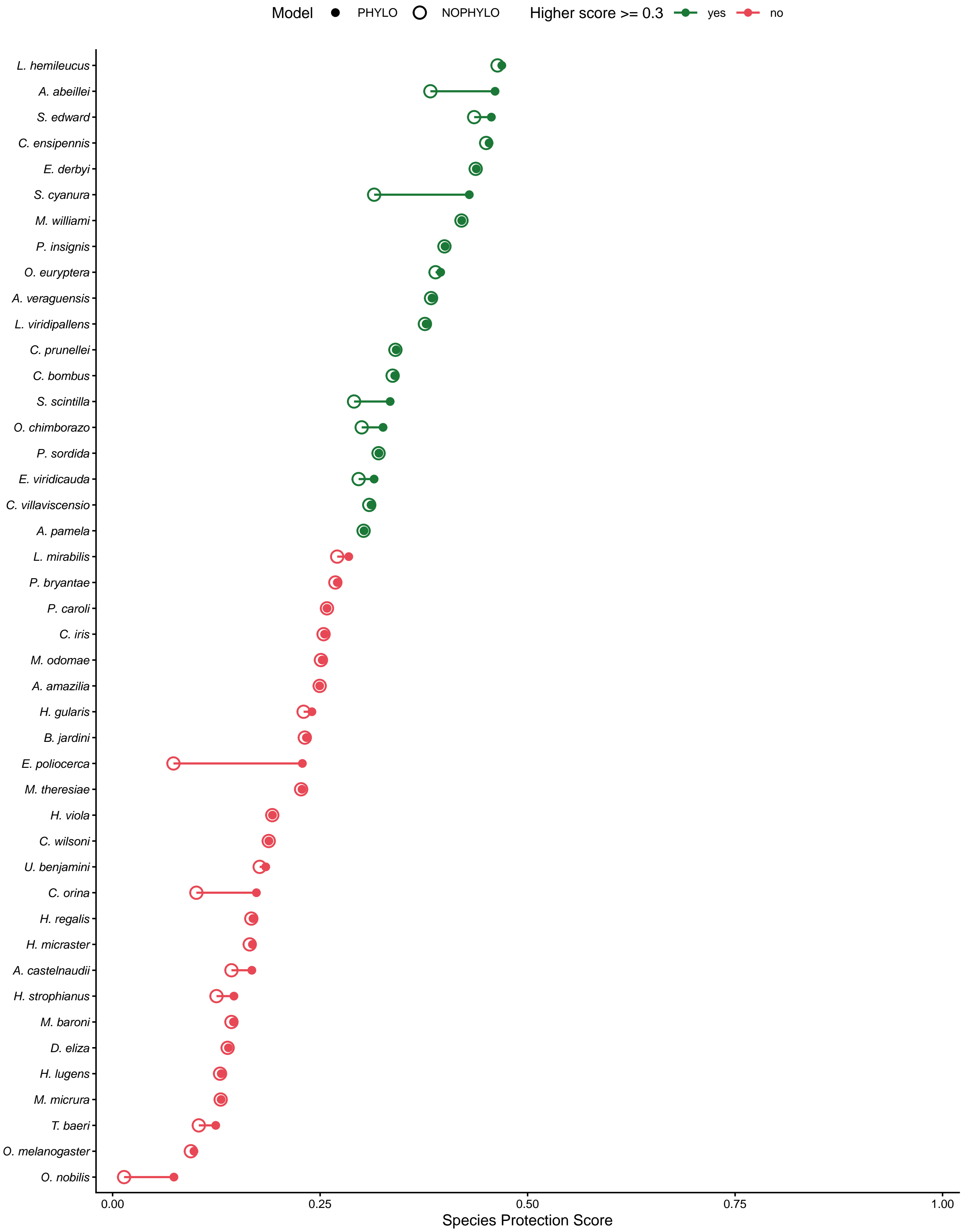

### NOPHYLO scores higher: 62 species (page 1 of 2)

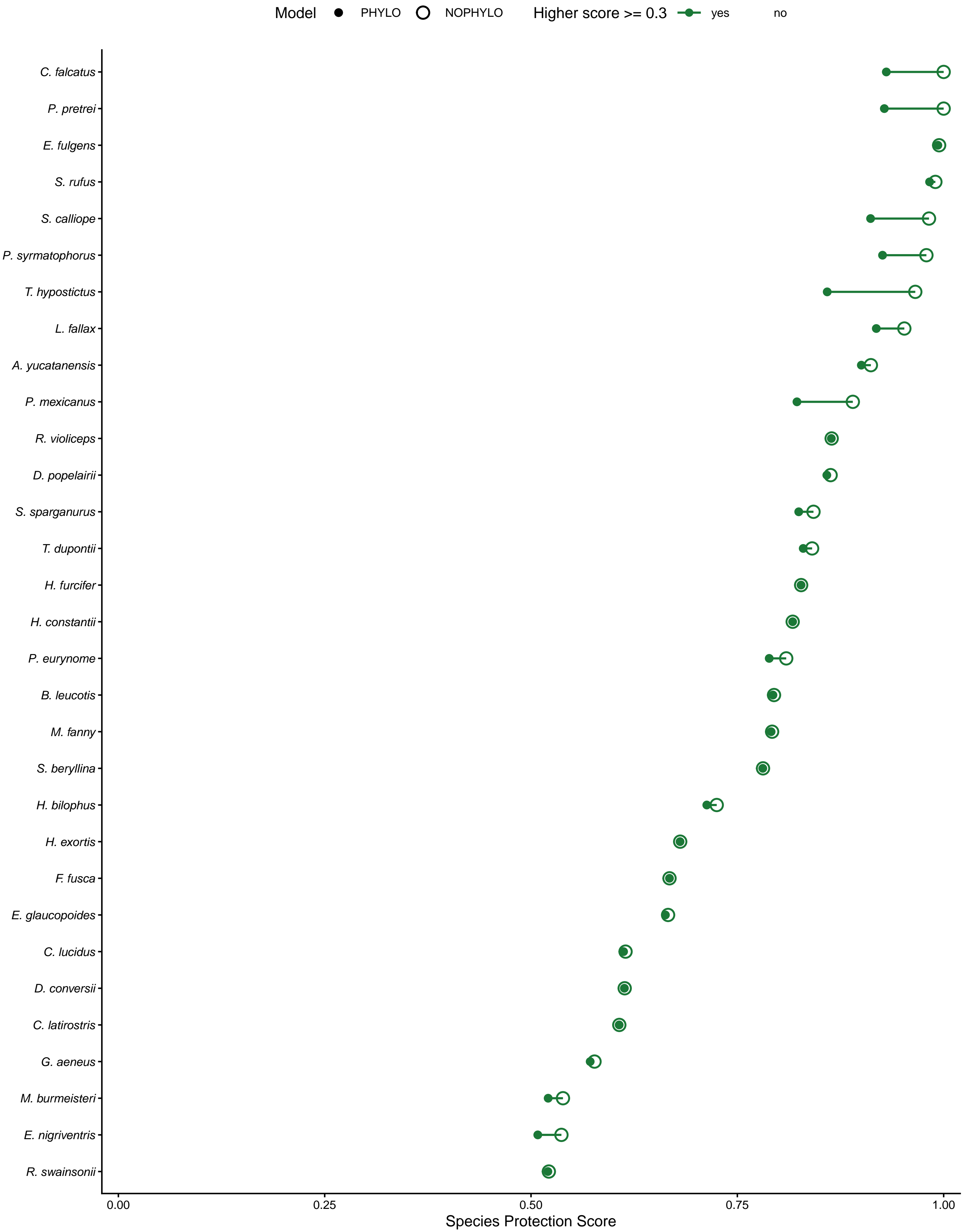

### NOPHYLO scores higher: 62 species (page 2 of 2)

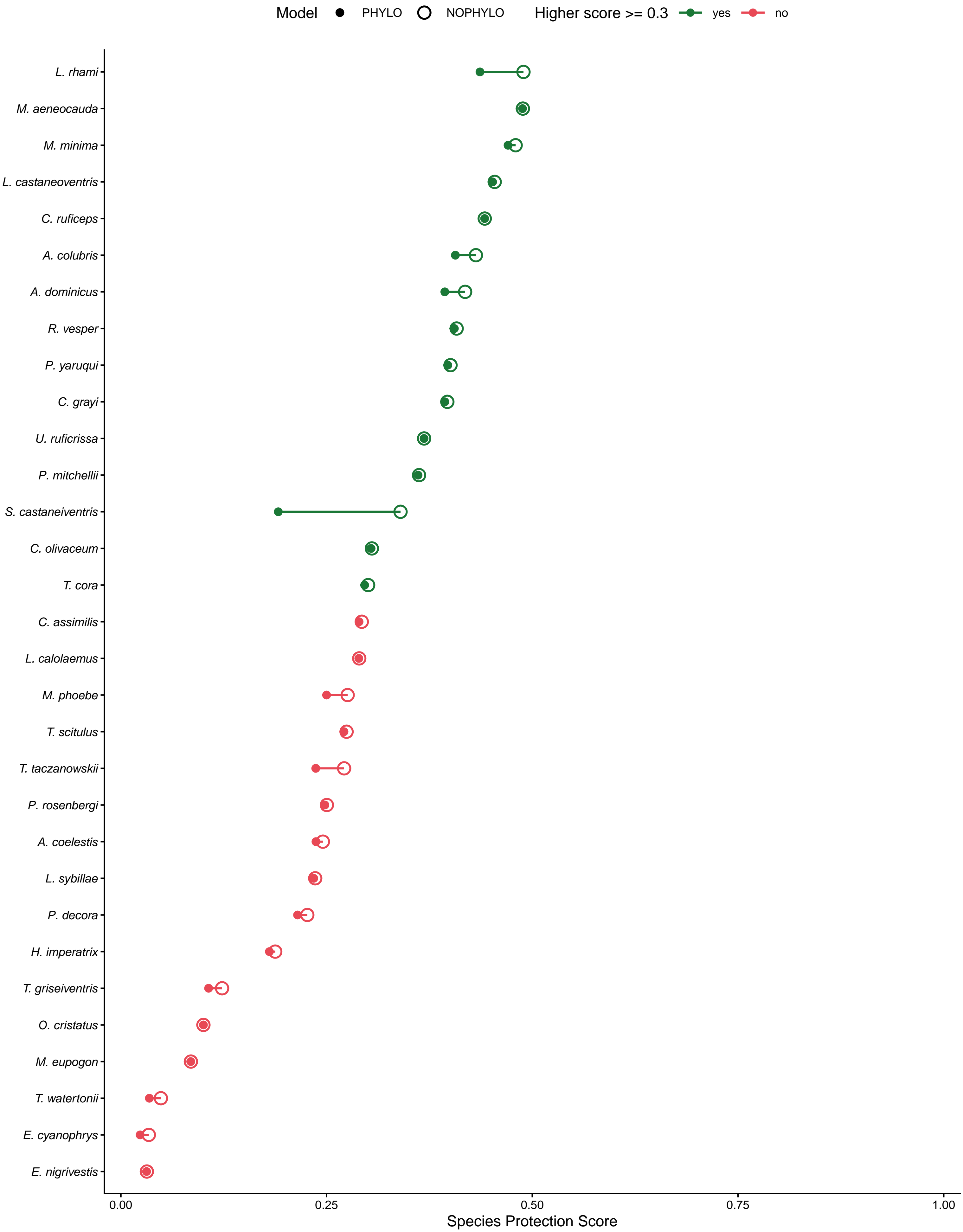

### Model specification and simulation framework

#### S1. Model specification

Throughout, $j = 1, \ldots, J$ indexes species, $k = 1, \ldots, K$ indexes covariates and $n$ indexes rows of the data (presence and background points). Models were fitted separately within each clade (Section S1.5).

##### S1.1 Presence–background likelihood

For each species, presence points (the 1 km cells with at least one record) and background points drawn within its modelling domain are combined into a single data set with response $y_n = 1$ for presences and $y_n = 0$ for background points. Following the Poisson presence–background formulation of point process models (Renner et al., 2015), responses are modelled as

$$
\begin{aligned}
y_n &\sim \text{Poisson}(\lambda_n), \\
\log \lambda_n &= \mathbf{x}_n^\top \boldsymbol{\beta}_{j[n]} + f_n + \log O_n,
\end{aligned}
\tag{1}
$$

where $j[n]$ is the species of row $n$, $\mathbf{x}_n$ contains an intercept column and the environmental and effort covariates, $\boldsymbol{\beta}_j$ are species $j$'s niche parameters, $f_n$ is an observation-level random effect that absorbs overdispersion, and $\log O_n$ is the expert-range offset (Section S1.2). The random effects are

$$
f_n \sim \mathcal{N}(0, \sigma_f^2). \tag{2}
$$

The modelling domain for each species was the union of its expert range map and its occurrence records. Background points were placed uniformly across this domain, excluding a buffer around each presence so that presence and background points did not share a cell. Predicted intensity, normalized to sum to 1 over the domain, gives the relative occurrence rate.

##### S1.2 Expert-informed range offset

To reduce overprediction where abiotic covariates underdetermine range boundaries, we include an expert-informed range offset following Ellis-Soto et al. (2021), as a proxy for unmeasured biotic and dispersal constraints. Letting $d(s)$ denote the signed distance from location $s$ to the nearest boundary of the species' expert range (negative inside the range, positive outside), the offset is a logistic function of distance:

$$
O(s) = \frac{L}{1 + \exp(c\, d(s))}, \tag{3}
$$

with $L = 1$ and curvature $c = 0.0002$, so that $O(s) \approx 1$ within the expert range and decays smoothly toward 0 beyond it. The offset enters Eq. (1) on the log scale, which is equivalent to multiplying the intensity by $O(s)$.

#### S1.3 Phylogenetic structure (PHYLO)

For each covariate $k$, the coefficients of all species, $\boldsymbol{\beta}_{\cdot k} = (\beta_{1k}, \ldots, \beta_{Jk})^{\top}$, receive a zero-mean Gaussian process prior over the phylogeny (Sharma et al., 2025):

$$\boldsymbol{\beta}_{\cdot k} \sim \mathrm{MVN}(\mathbf{0},\ \Sigma), \tag{4}$$

$$\Sigma[i,j] = \alpha^2 \exp\left(-\frac{d_{ij}^2}{2\rho^2}\right) + 10^{-6}\,\delta_{ij}, \tag{5}$$

where $d_{ij}$ is the patristic distance between species $i$ and $j$, computed after rescaling the tree so that its longest branch has length 1, $\alpha$ is the amplitude, $\rho$ is the length-scale governing how quickly niche similarity decays with phylogenetic distance, and the small diagonal term ensures numerical stability. The amplitude and length-scale are shared across covariates and estimated from the data, so the strength of phylogenetic structure is learned rather than fixed a priori. As shown in Sharma et al. (2025), these kernel parameters map onto the parameters of an Ornstein–Uhlenbeck model of niche evolution.

#### S1.4 Non-phylogenetic model (NOPHYLO)

To isolate the contribution of the phylogenetic Gaussian process, NOPHYLO replaces Eq. (4) with independent priors,

$$\beta_{jk} \sim \mathcal{N}(0, \sigma_B^2) \quad \text{for every species } j \text{ and covariate } k, \tag{6}$$

with a single scale $\sigma_B$ shared by all coefficients, so that no information is shared between species according to their relatedness. The likelihood, covariates, observation-level random effects and range offset are identical between PHYLO and NOPHYLO.

#### S1.5 Clade-wise fitting

To avoid imposing a single evolutionary structure across all hummingbirds, we divided the phylogeny at 10-Myr intervals into approximately 30 clades of 3–32 species and fitted the models independently within each clade. Each clade therefore has its own hyperparameters, allowing patterns of niche similarity to differ among lineages.

#### S1.6 Priors and inference

Priors were weakly informative half-normal distributions on all scale parameters:

| Parameter | Model | Prior |
| --- | --- | --- |
| GP amplitude $\alpha$ | PHYLO | Half-Normal$(0, 1)$ |
| GP length-scale $\rho$ | PHYLO | Half-Normal$(0, 1)$ |
| Coefficient scale $\sigma_B$ | NOPHYLO | Half-Normal$(0, 1)$ |
| Random-effect scale $\sigma_f$ | both | Half-Normal$(0, 1)$ |
| Niche parameters $\boldsymbol{\beta}$ | PHYLO | Eq. (4) |
| Niche parameters $\boldsymbol{\beta}$ | NOPHYLO | Eq. (6) |
| Random effects $f_n$ | both | $\mathcal{N}(0, \sigma_f^2)$ |

All models were implemented in Stan (Stan Development Team, 2024) and fitted with one chain of 8,000 iterations, including 3,000 warm-up iterations, thinned by 10 (500 retained draws). Convergence was assessed with the split-$\hat{R}$ statistic; all parameters had $\hat{R} < 1.01$. Analyses were performed in R.

##### S1.7 Conditional prediction for species without data

Because the coefficients follow a joint Gaussian process over the phylogeny, PHYLO can predict the niche of a species $j^*$ with no training records by conditioning on the coefficients of the species in the fitted model ($R$). Writing $\Sigma_{RR}$ for the covariance among fitted species, $\Sigma_{j^*R}$ for the covariance between $j^*$ and the fitted species, and $\Sigma_{j^*j^*} = \alpha^2 + 10^{-6}$, all computed from the full tree, the zero-mean Gaussian process gives, for each covariate $k$,

$$
\begin{aligned}
\beta_{j^*k} \mid \boldsymbol{\beta}_{Rk} &\sim \mathcal{N}\left(\tilde{\mu}_{j^*k},\ \tilde{\sigma}^2_{j^*}\right), \\
\tilde{\mu}_{j^*k} &= \Sigma_{j^*R}\,\Sigma_{RR}^{-1}\,\boldsymbol{\beta}_{Rk}, \\
\tilde{\sigma}^2_{j^*} &= \Sigma_{j^*j^*} - \Sigma_{j^*R}\,\Sigma_{RR}^{-1}\,\Sigma_{Rj^*}.
\end{aligned}
\tag{7}
$$

We drew $\beta_{j^*k}$ from this conditional at each posterior draw of $\alpha$, $\rho$ and $\boldsymbol{\beta}_{Rk}$, so the prediction propagates uncertainty in both the relatives' niches and the hyperparameters. The posterior mean of these draws was used to construct the intensity surface for species $j^*$. This procedure underlies the empirical held-out species experiment (main text, Fig. 2b) and the zero-record simulations (Section S2). NOPHYLO cannot produce predictions in this setting.

#### S2. Simulation framework

To test whether borrowing strength through the phylogeny recovers the niche parameters of a data-deficient species, we simulated data with known niche parameters and fitted phylogenetic and non-phylogenetic models while varying the amount of data available for one focal species. To isolate how information is shared through the phylogenetic Gaussian process, the simulation uses a Gaussian linear response rather than the presence–background likelihood of Section S1.1; the phylogenetic prior and conditional prediction follow the same structure as the empirical model.

**Phylogeny.** We simulated a single ultrametric phylogeny of six extant species under a pure-birth (Yule) process using `rbdtree()` in the `ape` package (Paradis, 2012), with a birth rate of 1, an extinction rate of 0 and a total tree height of 8 time units. Pairwise patristic distances $d_{ij}$ were computed with `cophenetic.phylo()` in `ape` (Paradis, 2012).

**True niche parameters.** For each of the two covariates $k$, true niche parameters were drawn directly from the phylogenetic Gaussian process,

$$
\boldsymbol{\beta}_{\cdot k} \sim \mathrm{MVN}(\mathbf{0},\ \Sigma), \qquad \Sigma[i,j] = \alpha^2 \exp\left(-\frac{d_{ij}^2}{2\rho^2}\right), \tag{8}
$$

with amplitude $\alpha = 1$ and length-scale $\rho = 2$, independently for each covariate (a diagonal jitter of $10^{-6}$ was added for numerical stability). New parameters were drawn for each random seed.

**Environmental covariates and responses.** For each seed, we sampled 200 sites at random from CHELSA climatologies (Karger et al., 2017) of mean annual temperature (bio1) and annual precipitation (bio12), and standardized both covariates to mean 0 and unit variance across the sampled sites. Responses for each species $j$ at site $i$ were generated as

$$
y_{ij} = \mathbf{x}_i^\top \boldsymbol{\beta}_j + \varepsilon_{ij}, \qquad \varepsilon_{ij} \sim \mathcal{N}(0, \sigma_y^2), \tag{9}
$$

with $\sigma_y = 1$. Sites were split at random into 70% training (140 sites) and 30% testing (60 sites).

**Data-deficiency experiments.** One focal species was made data-deficient by retaining only $n$ of its 140 training observations, with $n \in \{1, 2, 5, 10, 25, 50, 100\}$; the remaining five species kept all 140. The highest level, $n = 200$, exceeds the 140 training sites and therefore corresponds to the full training set. For the limiting case $n = 0$, the focal species was removed from the tree and the data, the models were fitted to the remaining five species, and its niche parameters were obtained by conditional prediction from the full-tree covariance, as in Section S1.7 but using the simulation model's covariance (below). Each level was replicated with 5 random seeds; within a seed, the true parameters and sites were identical across levels, and only the retained focal observations differed.

**Simulation models and priors.** The phylogenetic simulation model used the zero-mean Gaussian process prior of Eq. (4), with the kernel's diagonal augmented by a species-specific variance term $s_j$:

$$\Sigma[i, j] = \alpha^2 \exp\left(-\frac{d_{ij}^2}{2\rho^2}\right) + \left(10^{-4} + s_j\right) \delta_{ij}. \tag{10}$$

The non-phylogenetic simulation model gave each species independent coefficients, $\beta_{jk} \sim \mathcal{N}(0, \sigma_{B,j}^2)$, with a species-specific scale. Both used the Gaussian likelihood of Eq. (9) with a shared $\sigma_y$. Priors were:

| Parameter | Model | Prior |
| --- | --- | --- |
| GP amplitude $\alpha$ | phylogenetic | Half-Normal$(0, 2)$ |
| GP length-scale $\rho$ | phylogenetic | Half-Normal$(0, 10)$ |
| Species variance $s_j$ | phylogenetic | Half-Cauchy$(0, 2.5)$ |
| Species scale $\sigma_{B,j}$ | non-phylogenetic | Half-Cauchy$(0, 2.5)$ |
| Residual SD $\sigma_y$ | both | Half-Cauchy$(0, 2.5)$ |

Both models were fitted in Stan (Stan Development Team, 2024) via `cmdstanr` with one chain of 8,000 iterations, including 3,000 warm-up iterations, thinned by 10 (500 retained draws).

**Recovery metric.** Parameter recovery was measured as bias, the posterior mean minus the true parameter value, for the focal species. For $n \geq 1$, PHYLO and NOPHYLO estimates are the focal species' marginal posterior means; for $n = 0$, the PHYLO estimate is the mean of the conditional-prediction draws, and NOPHYLO cannot produce an estimate (main text, Fig. 2a).

### eBird occurrence counts by period (page 1 of 7)

| Species | Cluster | 2003–2023 (full) | 2003–2015 | 2003–2005 |
| --- | --- | ---: | ---: | ---: |
| Abeillia abeillei | Abeillia | 533 | 42 | 0 |
| Adelomyia melanogenys | Adelomyia | 9,893 | 681 | 12 |
| Aglaeactis castelnaudii | Aglaeactis | 273 | 16 | 1 |
| Aglaeactis cupripennis | Aglaeactis | 4,906 | 271 | 8 |
| Aglaeactis pamela | Aglaeactis | 73 | 7 | 0 |
| Aglaiocercus coelestis | Adelomyia | 5,332 | 300 | 4 |
| Aglaiocercus kingii | Adelomyia | 8,402 | 514 | 9 |
| Amazilia rutila | Amazilia2 | 26,192 | 2,515 | 45 |
| Amazilia tzacatl | Amazilia2 | 106,581 | 7,565 | 164 |
| Amazilia yucatanensis | Amazilia2 | 16,915 | 4,042 | 54 |
| Amazilis amazilia | Amazilia2 | 6,012 | 504 | 15 |
| Androdon aequatorialis | Androdon | 747 | 7 | 0 |
| Anthocephala floriceps | Abeillia | 268 | 19 | 0 |
| Anthracothorax dominicus | Anthracothorax | 1,239 | 224 | 2 |
| Anthracothorax mango | Anthracothorax | 696 | 145 | 3 |
| Anthracothorax nigricollis | Anthracothorax | 16,415 | 902 | 21 |
| Anthracothorax prevostii | Anthracothorax | 11,828 | 1,068 | 23 |
| Anthracothorax veraguensis | Anthracothorax | 430 | 15 | 1 |
| Anthracothorax viridigula | Anthracothorax | 113 | 18 | 0 |
| Anthracothorax viridis | Anthracothorax | 1,154 | 249 | 11 |
| Archilochus alexandri | Archilochus2 | 89,021 | 17,487 | 334 |
| Archilochus colubris | Archilochus2 | 335,190 | 58,165 | 922 |
| Avocettula recurvirostris | Anthracothorax | 37 | 0 | 0 |
| Basilinna leucotis | Abeillia | 12,360 | 1,339 | 22 |
| Basilinna xantusii | Abeillia | 863 | 161 | 0 |
| Boissonneaua flavescens | Boissonneaua | 6,720 | 369 | 7 |
| Boissonneaua jardini | Boissonneaua | 3,607 | 130 | 3 |
| Boissonneaua matthewsii | Boissonneaua | 3,975 | 524 | 8 |
| Calliphlox amethystina | Archilochus | 1,070 | 57 | 0 |
| Calothorax lucifer | Archilochus | 2,557 | 232 | 16 |
| Calypte anna | Archilochus2 | 497,484 | 102,960 | 1,443 |
| Calypte costae | Archilochus2 | 26,620 | 5,259 | 102 |
| Campylopterus duidae | Abeillia | 2 | 0 | 0 |
| Campylopterus ensipennis | Abeillia | 248 | 23 | 1 |
| Campylopterus falcatus | Abeillia | 734 | 55 | 0 |
| Campylopterus hemileucurus | Abeillia | 11,339 | 1,363 | 19 |
| Campylopterus hyperythrus | Abeillia | 28 | 2 | 0 |
| Campylopterus largipennis | Abeillia | 1,713 | 152 | 2 |
| Campylopterus villaviscensio | Abeillia | 437 | 34 | 0 |
| Chaetocercus bombus | Archilochus | 413 | 59 | 1 |

Count = number of eBird checklists on which the species was detected.
Species with zero records: 2003–2023 (full): 0; 2003–2015: 4; 2003–2005: 74.
The raw eBird data end in 2023. Species are the 277 modelled hummingbird species.

### eBird occurrence counts by period (page 2 of 7)

| Species | Cluster | 2003–2023 (full) | 2003–2015 | 2003–2005 |
| --- | --- | ---: | ---: | ---: |
| Chaetocercus mulsant | Archilochus | 7,080 | 513 | 11 |
| Chalcostigma herrani | Adelomyia2 | 1,165 | 23 | 1 |
| Chalcostigma olivaceum | Adelomyia2 | 80 | 18 | 1 |
| Chalcostigma ruficeps | Adelomyia2 | 216 | 42 | 0 |
| Chalcostigma stanleyi | Adelomyia2 | 696 | 58 | 1 |
| Chalybura buffonii | Chalybura | 8,547 | 378 | 18 |
| Chalybura urochrysia | Chalybura | 3,595 | 317 | 4 |
| Chionomesa fimbriata | Amazilia3 | 11,093 | 426 | 6 |
| Chionomesa lactea | Amazilia3 | 4,156 | 197 | 1 |
| Chlorestes candida | Amazilia3 | 9,774 | 828 | 19 |
| Chlorestes cyanus | Amazilia3 | 1,266 | 112 | 3 |
| Chlorestes eliciae | Amazilia3 | 4,160 | 326 | 2 |
| Chlorestes julie | Amazilia3 | 2,736 | 276 | 14 |
| Chlorestes notata | Amazilia3 | 1,347 | 156 | 6 |
| Chlorostilbon assimilis | Chlorostilbon | 3,159 | 252 | 5 |
| Chlorostilbon lucidus | Chlorostilbon | 16,744 | 721 | 18 |
| Chlorostilbon melanorhynchus | Chlorostilbon | 7,061 | 247 | 5 |
| Chlorostilbon mellisugus | Chlorostilbon | 3,560 | 218 | 5 |
| Chlorostilbon poortmani | Chlorostilbon | 969 | 30 | 2 |
| Chrysolampis mosquitus | Anthracothorax | 2,221 | 184 | 2 |
| Chrysuronia brevirostris | Amazilia2 | 1,015 | 171 | 7 |
| Chrysuronia coeruleogularis | Amazilia2 | 2,642 | 171 | 5 |
| Chrysuronia goudoti | Amazilia2 | 1,762 | 59 | 1 |
| Chrysuronia grayi | Amazilia2 | 532 | 23 | 0 |
| Chrysuronia leucogaster | Amazilia2 | 514 | 37 | 0 |
| Chrysuronia oenone | Amazilia2 | 4,205 | 200 | 5 |
| Chrysuronia versicolor | Amazilia2 | 2,443 | 137 | 5 |
| Coeligena bonapartei | Coeligena | 513 | 26 | 0 |
| Coeligena coeligena | Coeligena | 6,189 | 337 | 5 |
| Coeligena helianthea | Coeligena | 1,035 | 25 | 1 |
| Coeligena iris | Coeligena | 593 | 64 | 0 |
| Coeligena lutetiae | Coeligena | 2,631 | 129 | 5 |
| Coeligena orina | Coeligena | 36 | 4 | 0 |
| Coeligena phalerata | Coeligena | 589 | 73 | 0 |
| Coeligena prunellei | Coeligena | 466 | 19 | 0 |
| Coeligena torquata | Coeligena | 6,987 | 535 | 9 |
| Coeligena violifer | Coeligena | 571 | 90 | 1 |
| Coeligena wilsoni | Coeligena | 3,729 | 184 | 6 |
| Colibri coruscans | Colibri | 26,823 | 1,630 | 26 |
| Colibri delphinae | Colibri | 9,875 | 574 | 12 |

Count = number of eBird checklists on which the species was detected.
Species with zero records: 2003–2023 (full): 0; 2003–2015: 4; 2003–2005: 74.
The raw eBird data end in 2023. Species are the 277 modelled hummingbird species.

### eBird occurrence counts by period (page 3 of 7)

| Species | Cluster | 2003–2023 (full) | 2003–2015 | 2003–2005 |
|---|---|---:|---:|---:|
| Colibri serrirostris | Colibri | 1,340 | 70 | 1 |
| Colibri thalassinus | Colibri | 2,963 | 275 | 6 |
| Cynanthus canivetii | Chlorostilbon | 7,550 | 759 | 15 |
| Cynanthus doubledayi | Chlorostilbon | 1,016 | 137 | 2 |
| Cynanthus latirostris | Chlorostilbon | 50,115 | 6,365 | 74 |
| Discosura conversii | Discosura | 5,546 | 331 | 11 |
| Discosura langsdorffi | Discosura | 142 | 9 | 1 |
| Discosura longicaudus | Discosura | 50 | 8 | 0 |
| Discosura popelairii | Discosura | 1,375 | 122 | 1 |
| Doricha eliza | Archilochus | 1,414 | 72 | 2 |
| Doryfera johannae | Doryfera | 807 | 39 | 0 |
| Doryfera ludovicae | Doryfera | 2,217 | 99 | 4 |
| Elliotomyia chionogaster | Amazilia3 | 2,945 | 216 | 5 |
| Elliotomyia viridicauda | Amazilia3 | 829 | 75 | 4 |
| Ensifera ensifera | Ensifera | 3,953 | 222 | 5 |
| Eriocnemis aline | Eriocnemis | 319 | 69 | 0 |
| Eriocnemis cupreoventris | Eriocnemis | 566 | 27 | 0 |
| Eriocnemis derbyi | Eriocnemis | 678 | 7 | 1 |
| Eriocnemis glaucopoides | Eriocnemis | 90 | 2 | 2 |
| Eriocnemis luciani | Eriocnemis | 787 | 33 | 0 |
| Eriocnemis mosquera | Eriocnemis | 1,111 | 21 | 1 |
| Eriocnemis nigrivestis | Eriocnemis | 84 | 3 | 0 |
| Eriocnemis vestita | Eriocnemis | 2,180 | 113 | 3 |
| Eugenes fulgens | Eugenes | 16,082 | 2,175 | 44 |
| Eulampis holosericeus | Anthracothorax | 2,257 | 448 | 25 |
| Eulampis jugularis | Anthracothorax | 709 | 114 | 7 |
| Eupetomena cirrochloris | Amazilia | 1,625 | 81 | 0 |
| Eupetomena macroura | Amazilia | 10,987 | 393 | 6 |
| Eupherusa cyanophrys | Chalybura | 316 | 30 | 0 |
| Eupherusa eximia | Chalybura | 4,781 | 469 | 5 |
| Eupherusa nigriventris | Chalybura | 1,084 | 70 | 3 |
| Eupherusa poliocerca | Chalybura | 43 | 9 | 0 |
| Eupherusa ridgwayi | Chalybura | 152 | 16 | 1 |
| Eutoxeres aquila | Eutoxeres | 957 | 58 | 1 |
| Eutoxeres condamini | Eutoxeres | 156 | 9 | 0 |
| Florisuga fusca | Florisuga | 3,100 | 170 | 3 |
| Florisuga mellivora | Florisuga | 27,644 | 1,914 | 52 |
| Glaucis aeneus | Glaucis | 1,593 | 119 | 3 |
| Glaucis hirsutus | Glaucis | 4,088 | 408 | 8 |
| Goldmania bella | Chalybura | 29 | 4 | 0 |

Count = number of eBird checklists on which the species was detected.
Species with zero records: 2003–2023 (full): 0; 2003–2015: 4; 2003–2005: 74.
The raw eBird data end in 2023. Species are the 277 modelled hummingbird species.

### eBird occurrence counts by period (page 4 of 7)

| Species | Cluster | 2003–2023 (full) | 2003–2015 | 2003–2005 |
| --- | --- | ---: | ---: | ---: |
| Goldmania violiceps | Chalybura | 197 | 34 | 0 |
| Haplophaedia aureliae | Haplophaedia | 2,159 | 46 | 1 |
| Haplophaedia lugens | Haplophaedia | 129 | 4 | 0 |
| Heliactin bilophus | Androdon | 365 | 17 | 0 |
| Heliangelus amethysticollis | Heliangelus | 928 | 108 | 2 |
| Heliangelus exortis | Heliangelus | 4,462 | 218 | 4 |
| Heliangelus micraster | Heliangelus | 186 | 27 | 0 |
| Heliangelus regalis | Heliangelus | 157 | 32 | 1 |
| Heliangelus strophianus | Heliangelus | 749 | 51 | 4 |
| Heliangelus viola | Heliangelus | 402 | 44 | 0 |
| Heliodoxa aurescens | Heliodoxa | 889 | 78 | 1 |
| Heliodoxa branickii | Heliodoxa | 14 | 7 | 0 |
| Heliodoxa gularis | Heliodoxa | 23 | 1 | 0 |
| Heliodoxa imperatrix | Heliodoxa | 3,545 | 140 | 2 |
| Heliodoxa jacula | Heliodoxa | 9,641 | 863 | 19 |
| Heliodoxa leadbeateri | Heliodoxa | 2,830 | 181 | 4 |
| Heliodoxa rubinoides | Heliodoxa | 7,428 | 471 | 11 |
| Heliodoxa rubricauda | Heliodoxa | 1,343 | 109 | 1 |
| Heliodoxa schreibersii | Heliodoxa | 674 | 60 | 0 |
| Heliodoxa xanthogonys | Heliodoxa | 19 | 7 | 0 |
| Heliomaster constantii | Eugenes | 3,379 | 462 | 11 |
| Heliomaster furcifer | Eugenes | 1,607 | 75 | 1 |
| Heliomaster longirostris | Eugenes | 6,850 | 544 | 13 |
| Heliomaster squamosus | Eugenes | 493 | 10 | 0 |
| Heliothryx auritus | Androdon | 978 | 93 | 2 |
| Heliothryx barroti | Androdon | 7,099 | 580 | 12 |
| Hylocharis chrysura | Amazilia3 | 7,980 | 291 | 11 |
| Hylocharis sapphirina | Amazilia3 | 328 | 30 | 2 |
| Klais guimeti | Abeillia | 6,839 | 502 | 14 |
| Lafresnaya lafresnayi | Lafresnaya | 2,810 | 172 | 4 |
| Lampornis amethystinus | Eugenes | 1,470 | 214 | 2 |
| Lampornis calolaemus | Eugenes | 4,174 | 428 | 6 |
| Lampornis castaneoventris | Eugenes | 4,015 | 271 | 6 |
| Lampornis clemenciae | Eugenes | 7,250 | 1,201 | 29 |
| Lampornis hemileucus | Eugenes | 791 | 54 | 5 |
| Lampornis sybillae | Eugenes | 490 | 96 | 0 |
| Lampornis viridipallens | Eugenes | 2,282 | 169 | 0 |
| Lamprolaima rhami | Eugenes | 777 | 82 | 2 |
| Lesbia nuna | Adelomyia | 3,127 | 164 | 2 |
| Lesbia victoriae | Adelomyia | 6,338 | 468 | 7 |

Count = number of eBird checklists on which the species was detected.
Species with zero records: 2003–2023 (full): 0; 2003–2015: 4; 2003–2005: 74.
The raw eBird data end in 2023. Species are the 277 modelled hummingbird species.

### eBird occurrence counts by period (page 5 of 7)

| Species | Cluster | 2003–2023 (full) | 2003–2015 | 2003–2005 |
| --- | --- | ---: | ---: | ---: |
| Leucippus fallax | Amazilia | 856 | 32 | 0 |
| Leucochloris albicollis | Amazilia3 | 3,178 | 170 | 4 |
| Loddigesia mirabilis | Eriocnemis | 376 | 65 | 2 |
| Lophornis chalybeus | Discosura | 501 | 37 | 1 |
| Lophornis delattrei | Discosura | 1,022 | 91 | 1 |
| Lophornis pavoninus | Discosura | 15 | 1 | 0 |
| Mellisuga minima | Archilochus2 | 1,954 | 396 | 8 |
| Metallura aeneocauda | Adelomyia2 | 91 | 10 | 1 |
| Metallura baroni | Adelomyia2 | 304 | 16 | 0 |
| Metallura eupogon | Adelomyia2 | 40 | 6 | 0 |
| Metallura odomae | Adelomyia2 | 52 | 2 | 0 |
| Metallura phoebe | Adelomyia2 | 795 | 123 | 2 |
| Metallura theresiae | Adelomyia2 | 119 | 16 | 0 |
| Metallura tyrianthina | Adelomyia2 | 9,784 | 674 | 10 |
| Metallura williami | Adelomyia2 | 1,609 | 51 | 2 |
| Microchera albocoronata | Chalybura | 2,443 | 163 | 4 |
| Microchera chionura | Chalybura | 1,249 | 105 | 0 |
| Microchera cupreiceps | Chalybura | 2,620 | 246 | 9 |
| Microstilbon burmeisteri | Archilochus | 178 | 15 | 1 |
| Myrmia micrura | Archilochus | 480 | 47 | 1 |
| Myrtis fanny | Archilochus | 1,340 | 203 | 8 |
| Nesophlox evelynae | Archilochus2 | 1,738 | 276 | 2 |
| Ocreatus underwoodii | Boissonneaua | 8,388 | 441 | 9 |
| Opisthoprora euryptera | Adelomyia | 104 | 22 | 3 |
| Oreonympha nobilis | Adelomyia2 | 416 | 36 | 1 |
| Oreotrochilus chimborazo | Adelomyia | 692 | 33 | 0 |
| Oreotrochilus estella | Adelomyia | 847 | 140 | 0 |
| Oreotrochilus melanogaster | Adelomyia | 121 | 21 | 2 |
| Oreotrochilus stolzmanni | Adelomyia | 91 | 23 | 2 |
| Orthorhyncus cristatus | Abeillia | 3,264 | 601 | 31 |
| Oxypogon guerinii | Adelomyia2 | 280 | 13 | 1 |
| Panterpe insignis | Eugenes | 3,347 | 199 | 11 |
| Patagona gigas | Patagona | 5,367 | 620 | 10 |
| Phaeochroa cuvierii | Amazilia | 10,409 | 716 | 14 |
| Phaeoptila sordida | Chlorostilbon | 2,272 | 211 | 4 |
| Phaethornis anthophilus | Phaethornis2 | 2,155 | 91 | 3 |
| Phaethornis atrimentalis | Phaethornis2 | 359 | 29 | 0 |
| Phaethornis augusti | Phaethornis | 902 | 24 | 1 |
| Phaethornis bourcieri | Phaethornis2 | 312 | 39 | 3 |
| Phaethornis eurynome | Phaethornis | 1,968 | 87 | 3 |

Count = number of eBird checklists on which the species was detected.
Species with zero records: 2003–2023 (full): 0; 2003–2015: 4; 2003–2005: 74.
The raw eBird data end in 2023. Species are the 277 modelled hummingbird species.

### eBird occurrence counts by period (page 6 of 7)

| Species | Cluster | 2003–2023 (full) | 2003–2015 | 2003–2005 |
| --- | --- | ---: | ---: | ---: |
| Phaethornis griseogularis | Phaethornis2 | 1,400 | 62 | 2 |
| Phaethornis guy | Phaethornis | 16,245 | 1,427 | 21 |
| Phaethornis hispidus | Phaethornis2 | 1,241 | 71 | 3 |
| Phaethornis koepckeae | Phaethornis2 | 264 | 29 | 0 |
| Phaethornis longirostris | Phaethornis | 14,539 | 1,263 | 37 |
| Phaethornis longuemareus | Phaethornis2 | 417 | 93 | 4 |
| Phaethornis malaris | Phaethornis | 883 | 59 | 3 |
| Phaethornis mexicanus | Phaethornis | 191 | 17 | 1 |
| Phaethornis nattereri | Phaethornis2 | 31 | 1 | 0 |
| Phaethornis philippii | Phaethornis2 | 73 | 8 | 0 |
| Phaethornis pretrei | Phaethornis | 4,641 | 138 | 3 |
| Phaethornis ruber | Phaethornis2 | 2,276 | 204 | 4 |
| Phaethornis striigularis | Phaethornis2 | 19,567 | 1,453 | 36 |
| Phaethornis subochraceus | Phaethornis | 72 | 4 | 1 |
| Phaethornis superciliosus | Phaethornis | 394 | 31 | 0 |
| Phaethornis syrmatophorus | Phaethornis | 3,697 | 169 | 4 |
| Phaethornis yaruqui | Phaethornis | 5,379 | 209 | 4 |
| Philodice bryantae | Archilochus | 1,395 | 125 | 2 |
| Philodice mitchellii | Archilochus | 5,221 | 260 | 6 |
| Phlogophilus harterti | Phlogophilus | 149 | 4 | 0 |
| Polyerata amabilis | Amazilia3 | 5,526 | 384 | 11 |
| Polyerata decora | Amazilia3 | 2,476 | 209 | 2 |
| Polyerata rosenbergi | Amazilia3 | 570 | 30 | 1 |
| Polyonymus caroli | Adelomyia | 189 | 32 | 0 |
| Polytmus guainumbi | Polytmus | 495 | 19 | 0 |
| Polytmus milleri | Polytmus | 8 | 0 | 0 |
| Polytmus theresiae | Polytmus | 398 | 41 | 0 |
| Pterophanes cyanopterus | Ensifera | 2,543 | 98 | 3 |
| Ramosomyia violiceps | Amazilia | 13,307 | 754 | 25 |
| Ramphodon naevius | Ramphodon | 1,422 | 90 | 0 |
| Ramphomicron microrhynchum | Adelomyia | 1,046 | 36 | 1 |
| Rhodopis vesper | Archilochus | 2,543 | 333 | 7 |
| Riccordia bicolor | Chlorostilbon | 48 | 10 | 0 |
| Riccordia maugaeus | Chlorostilbon | 1,624 | 451 | 14 |
| Riccordia ricordii | Chlorostilbon | 6,656 | 990 | 43 |
| Riccordia swainsonii | Chlorostilbon | 442 | 87 | 0 |
| Sappho sparganurus | Adelomyia | 2,691 | 124 | 2 |
| Saucerottia beryllina | Amazilia | 9,813 | 1,109 | 22 |
| Saucerottia castaneiventris | Amazilia2 | 180 | 14 | 0 |
| Saucerottia cyanocephala | Amazilia | 9,656 | 963 | 12 |

Count = number of eBird checklists on which the species was detected.
Species with zero records: 2003–2023 (full): 0; 2003–2015: 4; 2003–2005: 74.
The raw eBird data end in 2023. Species are the 277 modelled hummingbird species.

### eBird occurrence counts by period (page 7 of 7)

| Species | Cluster | 2003–2023 (full) | 2003–2015 | 2003–2005 |
| --- | --- | ---: | ---: | ---: |
| Saucerottia cyanura | Amazilia | 801 | 90 | 0 |
| Saucerottia edward | Amazilia | 5,767 | 451 | 18 |
| Saucerottia saucerottei | Amazilia | 10,240 | 286 | 3 |
| Saucerottia tobaci | Amazilia2 | 4,634 | 403 | 11 |
| Saucerottia viridigaster | Amazilia2 | 738 | 8 | 1 |
| Schistes geoffroyi | Schistes | 356 | 40 | 3 |
| Selasphorus calliope | Archilochus2 | 14,072 | 2,731 | 54 |
| Selasphorus flammula | Archilochus2 | 5,009 | 406 | 9 |
| Selasphorus heloisa | Archilochus2 | 864 | 74 | 4 |
| Selasphorus platycercus | Archilochus2 | 52,129 | 8,503 | 169 |
| Selasphorus rufus | Archilochus2 | 75,029 | 14,411 | 247 |
| Selasphorus sasin | Archilochus2 | 81,656 | 16,784 | 88 |
| Selasphorus scintilla | Archilochus2 | 4,459 | 300 | 3 |
| Sephanoides fernandensis | Sephanoides | 7 | 1 | 0 |
| Sephanoides sephaniodes | Sephanoides | 12,285 | 1,022 | 5 |
| Stephanoxis lalandi | Abeillia | 235 | 12 | 1 |
| Talaphorus chlorocercus | Amazilia | 422 | 41 | 1 |
| Taphrolesbia griseiventris | Adelomyia | 81 | 13 | 0 |
| Taphrospilus hypostictus | Amazilia | 1,611 | 131 | 0 |
| Thalurania colombica | Chalybura | 16,550 | 588 | 11 |
| Thalurania furcata | Chalybura | 5,905 | 440 | 8 |
| Thalurania glaucopis | Chalybura | 6,339 | 355 | 5 |
| Thalurania watertonii | Chalybura | 72 | 0 | 0 |
| Thaumasius baeri | Amazilia | 159 | 40 | 1 |
| Thaumasius taczanowskii | Amazilia | 509 | 104 | 11 |
| Thaumastura cora | Archilochus | 1,291 | 165 | 6 |
| Threnetes leucurus | Glaucis | 365 | 21 | 1 |
| Threnetes ruckeri | Glaucis | 1,997 | 196 | 6 |
| Tilmatura dupontii | Archilochus | 828 | 98 | 1 |
| Topaza pella | Topaza | 160 | 18 | 0 |
| Topaza pyra | Topaza | 133 | 11 | 0 |
| Trochilus polytmus | Amazilia | 1,568 | 266 | 11 |
| Trochilus scitulus | Amazilia | 385 | 64 | 1 |
| Uranomitra franciae | Amazilia2 | 11,518 | 536 | 14 |
| Urochroa bougueri | Urochroa | 1,394 | 46 | 1 |
| Urosticte benjamini | Boissonneaua | 3,273 | 199 | 6 |
| Urosticte ruficrissa | Boissonneaua | 358 | 22 | 0 |

Count = number of eBird checklists on which the species was detected.
Species with zero records: 2003–2023 (full): 0; 2003–2015: 4; 2003–2005: 74.
The raw eBird data end in 2023. Species are the 277 modelled hummingbird species.
